# Genotype-resolved single-cell transcriptomics reveals context-dependent effects of genetic variants

**DOI:** 10.64898/2026.12.10.772077

**Authors:** Han Yang, Xintong Chen, Jin Zhu, Wenyan Wu, Yifan Sun, Jesse Gerwein, Cooper Beaman, Zhen Ye, Yin Shen

## Abstract

Human genetic studies have identified a rapidly growing number of genes and genetic variants associated with human diseases and traits. Translating these genetic discoveries into biological mechanisms requires systematic functional characterization of the implicated variants. Variants within the same gene or regulatory element can exert heterogeneous and context-dependent effects, necessitating characterization of individual variants in biologically relevant cell types. Yet most functional studies interrogate relatively few variants or limited phenotypes, failing to capture the diverse consequences of genetic variation. Here, we developed Genotype-Resolved Individual-cell Transcriptomics (GRIT-seq), a scalable and cost-effective approach that enables genotype-resolved single-cell transcriptomic profiling with a standard droplet digital PCR (ddPCR) platform. By coupling GRIT-seq with prime editing, we directly linked individual genetic variants to their transcriptional consequences. Applying this approach to disease-associated coding and noncoding variants revealed variant-specific and cellular-context-dependent effects, including regulatory effects of schizophrenia-associated noncoding variants that emerged specifically upon neuronal differentiation. In addition, rare variants in *SETD1A*, a major schizophrenia risk gene, exhibited distinct effects on neuronal states and transcriptional programs, underscoring the importance of resolving variant effects individually. Together, these results establish GRIT-seq as an accessible and scalable framework for mapping genetic variation to cellular function, enabling systematic, context-resolved functional annotation of human genetic variation and helping bridge the gap between genetic discovery and biological mechanism.

## Introduction

Advances in genome sequencing and human genetics are identifying coding and noncoding variants associated with human diseases and traits at an unprecedented rate, yet our capacity to determine their functional consequences has not kept pace. Expression quantitative trait locus (eQTL) analyses have linked genetic variation to gene expression across diverse tissues and cell types^1^, but often cannot distinguish causal variants from correlated variants within regions of high linkage disequilibrium (LD). Indeed, using prime editing (PE) to test two tightly linked AD risk variants within a high-LD locus revealed that they exert distinct functional effects in human induced pluripotent stem cell (iPSC)-derived microglia^2^, highlighting the importance of variant-level functional interrogation.

Massively parallel reporter assays (MPRAs) enable thousands of regulatory sequences and variants to be tested simultaneously, but measure activity outside their native genomic context^3,4^. CRISPR-based perturbation screens provide a complementary strategy for interrogating endogenous regulatory elements and genes at scale, but lack the resolution to pinpoint the effects of specific genetic variants^5–8^. Precision genome-editing technologies, including base and prime editing, can install defined variants at endogenous loci, providing a powerful means to establish variant-level functional effects^9,10^. However, conventional editing experiments typically characterize variants individually, limiting the number of variants and phenotypes that can be interrogated.

To enable scalable characterization of genetic variants, pooled variant-level screening approaches using prime or base editing have been developed^11–14^. These approaches substantially increase throughput by introducing libraries of editing guide RNAs into pooled cell populations and linking guide abundance to selected phenotypes. However, such pooled screens are typically limited to predefined phenotypic readouts and obscure biologically important context-dependent effects. A scalable approach that directly links the actual genotype of individual cells to rich molecular phenotypes would enable genetic variants to be characterized at substantially greater resolution.

Single-cell profiling provides an opportunity to resolve variant effects across molecular phenotypes and heterogeneous cellular states. However, guide identity does not necessarily represent the genotype of an individual cell because genome editing can produce heterogeneous outcomes, including unedited, heterozygous, and homozygous genotypes as well as unintended editing products. Direct measurement of cellular genotype is therefore important for accurately assigning molecular phenotypes to specific genetic variants. Yet jointly measuring genomic genotype and gene expression in the same cell remains technically challenging. Existing approaches differ in cell throughput, genomic coverage and measurement sensitivity: difficult to scale to large numbers of variants^15–17^. More scalable approaches that infer genotypes from transcripts or accessible chromatin are constrained by gene expression or chromatin accessibility^18–20^, limiting the range of variants they can assess. GoT–ChA overcomes this limitation by directly genotyping genomic DNA alongside single-cell chromatin accessibility profiling, so that genotyping capture does not depend on gene expression or chromatin accessibility at the target locus^21^. However, it does not directly measure gene expression. More broadly, sparse genomic coverage and allelic dropout can compromise variant detection and zygosity assignment in single-cell DNA genotyping. SDR-seq^22^ and scG2P^23^ use targeted PCR enrichment for both genotyping and transcript profiling to link genomic variation to gene expression in individual cells, although transcript profiling in both studies was limited to hundreds of genes. Furthermore, SDR-seq^22^, scG2P^23^ and STAG-seq^24^ use commercial genotyping platforms, whose instrumentation and consumable costs may constrain their use in large-scale screens ($0.45/cell for genotyping library only). Together, these limitations highlight the need for an accessible, scalable approach that combines direct genomic genotyping with broader, customizable expression profiling without relying on specialized commercial single-cell platforms. We previously applied single-cell Hybridization of Probes to RNA sequencing (HyPR-seq)^25^ to quantify gene expression changes after CRISPRi perturbation of genes and candidate cis-regulatory elements (cCREs) in iPSC-derived neurons and microglia^2,26^. Building on this framework, we developed Genotype-Resolved Individual-cell Transcriptomics (GRIT-seq), which measures genotypes and gene expression in the same cell using a standard droplet digital PCR (ddPCR) platform (**Fig. 1a**), costing only $0.015 per cell for genotyping and gene expression library preparation. We then coupled GRIT-seq with prime editing to directly associate editing outcomes with their transcriptional consequences. Using prime editing of disease-associated noncoding variants followed by GRIT-seq, we identified variants with gene regulatory effects that differed between iPSCs and differentiated neurons, demonstrating the importance of cellular context for functional variant interpretation. We further applied GRIT-seq to rare variants in *SETD1A*, a major schizophrenia risk gene, and found that individual variants produced distinct effects on neuronal states and transcriptional programs. Together, these studies establish GRIT-seq as an accessible framework for resolving the functional consequences of genetic variation at individual-variant and single-cell resolution and provide a strategy for systematic, context-resolved functional annotation of human genetic variation.

**Fig. 1.**
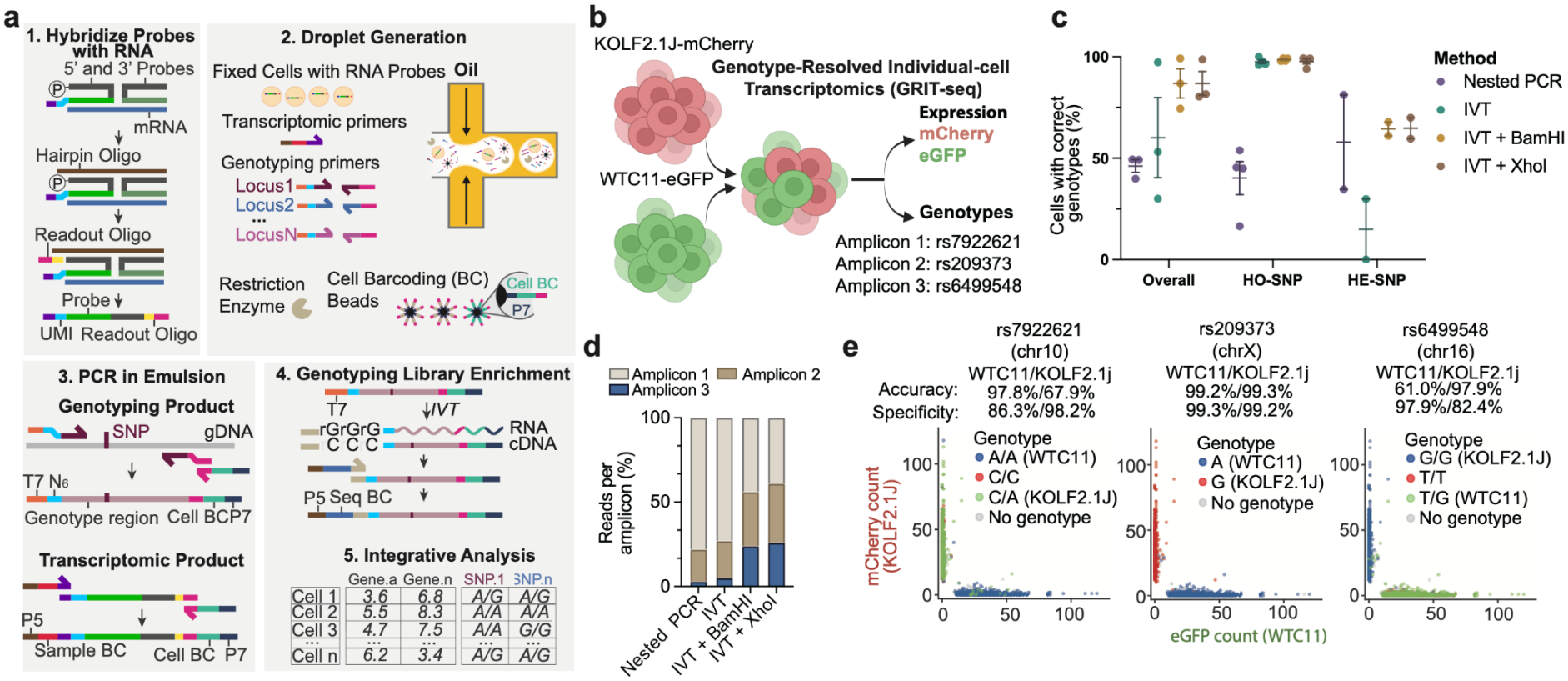
Development and optimization of single-cell genotyping and gene expression co-assay, GRIT-seq. **a,** Schematic of the workflow. RNA-targeting probes are hybridized to fixed cells and processed through hairpin recognition and readout oligonucleotide ligation. Cells are encapsulated in droplets with barcoded beads, transcriptomic and genotyping primers, and a restriction enzyme. Emulsion PCR generates transcriptomic and genomic amplicons with shared cell barcodes. Genotyping products are enriched through T7-mediated in vitro transcription (IVT), reverse transcription, and amplification. BC, barcode; UMI, unique molecular identifier; N₆, six-nucleotide random sequence. **b,** Experimental design for assessing genotyping accuracy using a mixture of mCherry+ KOLF2.1J and eGFP+ WTC11 iPSCs. Genotypes at three loci (rs7922621, rs209373 and rs6499548) are compared with reporter-defined cell identities. **c,** Percentage of cells with correct genotype assignments overall and at homozygous (HO-SNP) and heterozygous (HE-SNP) sites, comparing nested PCR, IVT, IVT with BamHI or XhoI. Horizontal lines and error bars indicate mean ± s.e.m.. **d,** Proportion of genotyping reads assigned to each of the three amplicons under the indicated conditions. **e**, eGFP and mCherry transcript counts in individual cells following IVT-mediated amplification and BamHI digestion, colored by genotype assignment at each locus. Expected cell line-specific genotypes are indicated in parentheses.

## Results

### Develop GRIT-seq for genotype-resolved single-cell transcriptomic analysis

In HyPR-seq^25^, paired initiator probes hybridize to target transcripts and recruit a metastable hairpin oligonucleotide. Ligation of a readout oligonucleotide generates DNA products that are subsequently barcoded and amplified by emulsion PCR for single-cell expression profiling. To link genetic variants to gene expression in individual cells, we first optimized fixation to permit genomic DNA amplification while maintaining compatibility with probe-based gene expression profiling. Genomic DNA amplification was strongly inhibited under the original HyPR-seq fixation condition with 4% formaldehyde. Further reduction of the formaldehyde concentration to 1% did not improve DNA amplification efficiency (**Extended Data Fig. 1a**). We therefore evaluated glyoxal fixation, previously used in SDR-seq^22^, and found that it also supported robust amplification of the tested genomic targets in our probe-based profiling workflow (**Extended Data Fig. 1a-c)**.

A key design objective of GRIT-seq was to enable accurate single-cell genotype calling by preserving the linkage between genomic amplicons and cell barcodes during amplification. We first evaluated a PCR-based design as described in SDR-seq^22^ in which genotyping primers were incorporated into droplet PCR to amplify and barcode genomic amplicons, followed by nested PCR after emulsion breakage to enrich the genotyping library (**Extended Data Fig. 2a**). We mixed eGFP-expressing WTC11 iPSCs and mCherry-expressing KOLF2.1J iPSCs at a 1:1 ratio. We targeted eGFP and mCherry transcripts with three RNA probes each, together with three genomic loci containing three variants that distinguish the two cell lines with genotyping primers (**Fig. 1b**). Reporter expression clearly separated the two populations, and genotyping reads were recovered from expression-associated cell barcodes (**Extended Data Fig. 2b–c**). However, genotype assignments showed only an average concordance of 46.8% with cell identities assigned by reporter expression, indicating successful amplicon recovery but inaccurate genotype–barcode linkage (**Fig. 1c and Extended Data Fig. 2d**).

We hypothesized that PCR amplification after emulsion breakage can cause recombination, disrupting barcode-genotype linkage. We added a T7 promoter sequence to the 5′ end of one primer in each genotyping primer pair, enabling replacing PCR amplification with IVT-mediated linear amplification after emulsion breakage. The resulting RNA products were converted to DNA through reverse transcription and template switching, followed by limited-cycle PCR to generate genotyping sequencing libraries (**Fig. 1a**). This strategy improved genotype and gene expression concordance for homozygous genotypes (range 96.0-100% vs. 16.5-53.9% using PCR-based genotyping method) and enabled genotype-based separation of eGFP- and mCherry-expressing cells. For example, concordance was 99.4% for the homozygous SNP in KOLF2.1J rs6499548 (**Fig. 1c and Extended Data Fig. 2d).** These results support T7-mediated linear amplification as a key strategy for preserving genotype–barcode linkage in GRIT-seq.

Nevertheless, genotyping accuracy was lower for heterozygous SNPs (0%-29.9%; **Fig. 1c**), while the genotyping recovery remained uneven across loci, with the rs7922621 amplicon remaining the most underrepresented (**Fig. 1d and Extended Data Fig. 2c**). To further improve genotyping accuracy and genomic template accessibility, we incorporated restriction enzyme digestion during emulsion PCR to fragment genomic DNA and improve template accessibility for amplification^27^. Both BamHI and XhoI improved the balance of amplicon recovery across the three loci (**Fig. 1d and Extended Data Fig. 2c**). Furthermore, restriction enzyme digestion increased total genotyping accuracy to 74.5–99.4%, compared with 30.0–97.3% with IVT alone (**Fig. 1c**), and improved genotype-based separation of eGFP- and mCherry-expressing cells (**Extended Data Fig. 2d**). Homozygous genotype calls maintained high accuracy (97.8–99.3%, **Fig. 1e**). Heterozygous genotype calls showed high specificity (97.9–98.2%), with accuracy reaching 61.0–67.9%, approximately twice that achieved with IVT alone (**Fig. 1e**). We note that the remaining lower accuracy for heterozygous may reflect allelic dropout in a subset of cells, which could cause some heterozygous cells to be misclassified as either homozygous genotype. Nevertheless, the high specificity of heterozygous genotype calls supports their reliability even when heterozygous cells are rare, whereas calls in rare homozygous populations warrant cautious interpretation in downstream analyses. Together, T7-mediated linear amplification and restriction enzyme digestion substantially improved genotyping accuracy.

### GRIT-seq enables scalable genotype–expression profiling and rare-genotype detection

Having established accurate genotype-barcode linkage, we next evaluated GRIT-seq using three paired genotyping-expression libraries assessing the expression of 24 genes and the genotypes of 3, 27, or 51 SNPs. Specifically, we applied GRIT-seq using mixed KOLF2.1J iPSCs and WTC11-iNgn2 iPSC-induced neurons. Expression-based clustering and per-cell variant allele fractions analysis separated the two populations independently (**Fig. 2a**). Using expression profile determined cell identity as the label reference, genotype concordance among confidently assigned cells was 98.5% (n = 943), 97.8% (n = 2,827), and 97.1% (n = 3,185) as the genotyping panel increased from 3 to 27 and 51 amplicons, respectively (**Fig. 2a**). Linked genotype and expression embeddings further showed cell type separation at the individual cell level (**Extended Data Fig. 3a**). Thus, GRIT-seq can independently resolve cell types through both modalities and maintains high genotype-expression concordance as the genotyping panel expands.

**Fig. 2.**
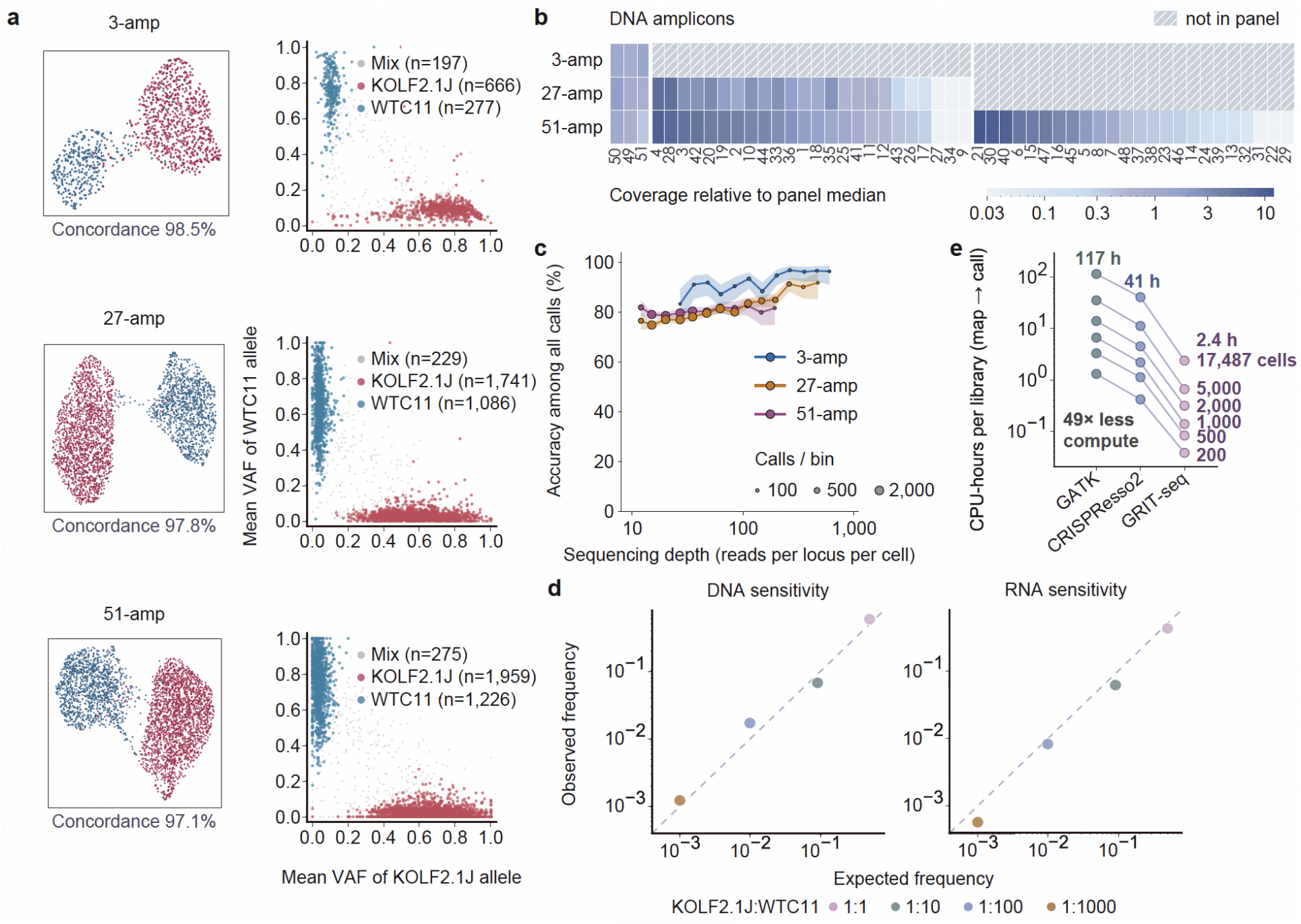
Performance and scalability of joint targeted RNA and DNA profiling. **a,** RNA UMAPs (left) and per-cell mean variant-allele-frequency (VAF) plots (right) for 3-, 27- and 51-amplicon libraries of KOLF2.1J (day 0; red), WTC11 iPSC-derived neurons (day 3; blue) and mixed cells (grey). Concordance between genotype and gene expression donor labels, excluding mixed cells, was 98.5% (n = 943), 97.8% (n = 2,827), and 97.1% (n = 3,185). **b,** Mean DNA reads per cell per amplicon, normalized to each panel median. **c,** Genotype accuracy versus reads per locus per cell for calls with >10 reads and bins of at least 100 calls (1 call = 1 SNP x 1 cell). Point area denotes calls and ribbons indicate 95% Wilson score confidence intervals. **d,** Observed KOLF2.1J frequencies from independent DNA-genotype (left) and RNA-reporter (right) assignments across 1:1 to 1:1,000 mixtures; the dashed line is identity and one library is shown per ratio. **e,** CPU hours from mapping through calling for PE screen library (200–17,487 cells). At 17,487 cells, GRIT-seq, CRISPResso2 and GATK required 2.38, 41.1 and 116.6 CPU h.

We next examined whether GRIT-seq maintained quantitative expression measurements and genotyping performance as the genotyping panel expands. Gene expression measurements were highly consistent across the three experiments, identifying highly correlated differentially expressed genes (**Extended Data Fig. 3b**). Within each genotyping panel, coverage was balanced across most amplicons with an exception for amplicons 9, 27, and 34 between the 27- and 51-genotyping panels, suggesting amplicon-specific differences in amplification efficiency rather than a panel-wide loss of coverage (**Fig. 2b**). Owing to insufficient reads, 1 of 27 and 9 of 51 amplicons were excluded from downstream analysis. Genotyping accuracy ranged from 83.3-96.9% for the 3-amplicon panel (95% CI, 74.9-98.6%), 74.8-92.0% for the 27-amplicon panel (95% CI, 72.9-95.6%), and 78.7-82.6% for the 51-amplicon panel (95% CI, 74.8-86.9%) (**Fig. 2c**). Together, these results demonstrate that GRIT-seq maintained quantitative gene expression measurements and accurate overall genotyping assignments as the panel expanded.

To assess the suitability of GRIT-seq for genome-editing screens, we next evaluated its ability to detect rare genotypes. This is particularly important because the intended edited events may occur in only a small fraction of cells. We therefore diluted mCherry-expressing KOLF2.1J into eGFP-expressing WTC11 iPSCs at ratios of 1:1, 1:10, 1:100, and 1:1000 and measured KOLF2.1J frequency independently from three KOLF2.1J-specific SNP genotypes (rs209373, rs7922621, and rs6499548) and reporter expression. Both measurements tracked the dilution over three orders of magnitude and detected the rare population in the 1:1,000 mixture (**Fig. 2d**). Our results demonstrate that GRIT-seq can identify rare cell populations at approximately 0.1% abundance.

### Benchmarking the accuracy and computational efficiency of the GRIT-seq analysis pipeline

Single-cell genotype calling becomes computationally intensive as the number of cells and targeted loci increases, motivating the development of an efficient end-to-end analysis pipeline. We therefore developed the GRIT-seq pipeline for joint analysis of gene expression and genotyping. In our mixing experiments with reporter-labeled KOLF2.1J and WTC11 iPSCs, reporter-defined cell identities provided an independent reference for benchmarking genotype calling. We compared our pipeline with GATK HaplotypeCaller^28^, which was used by SDR-seq^22,29^, and CRISPResso2, developed for bulk genome-editing analysis^30^. To improve genotype-calling accuracy, the GRIT-seq genotyping workflow retains high-confidence singlet barcodes, applies sample-specific amplicon coverage filters, and requires sufficient molecule support and alignment quality for each cell-locus pair. Genotypes with ambiguous allele ratios were left uncalled (see methods). Applying the GRIT-seq analysis pipeline yielded similar genotyping accuracy for both homozygous and heterozygous loci using previously published SDR-seq datasets (**Extended Data Fig. 3c**). Notably, allelic dropout can lead to misclassification of heterozygous cells as homozygous, resulting in contamination of homozygous genotype groups rather than the reverse. Our pipeline demonstrated improved heterozygous genotype calling at loci with lower detection rates. Using the published SDR-seq datasets, for loci with detection rates below 80%, GRIT-seq achieved a higher proportion of correctly heterozygous genotype calls, whereas both pipelines showed similar performance at loci with detection rates above 80% (**Extended Data Fig. 3d**). This improvement is likely attributable to the amplicon-level variant discovery strategy, which aggregates sequencing information across cells to identify candidate alleles before individual cell genotyping, rather than relying on per-cell variant discovery as in GATK HaplotypeCaller.

During preprocessing, GRIT-seq records the variants supported by each aligned read pair and the positions at which that pair can provide a reliable allele call. The pipeline then counts allele support at each locus for each cell using these records, without realigning or reassembling reads for individual cells. This design enabled the GRIT-seq analysis pipeline to process 17,000 cells in only 2.4 CPU-hours, representing a 49- and 17-fold reduction in computing time compared to GATK used in SDR-seq and CRISPResso2, respectively (**Fig. 2e**). The optimized HyPR branch also reduced computational cost across 200 to 29,000 cells, using 5.2- to 8.0-fold less CPU time than the original HyPR-seq workflow. At 29,000 cells, average CPU time decreased from 25.38 to 3.45 h, a 7.3-fold reduction, and wall time decreased from 13.6 to 2.3 h, a 5.9-fold reduction (**Extended Data Fig. 3e**). In summary, the end-to-end GRIT-seq computational framework enables highly accurate and efficient joint profiling of single-cell transcriptomes and targeted genomic variants, yielding enhanced detection sensitivity for heterozygous alleles even at low-coverage loci.

### Using GRIT-seq to characterize variant function in combination with genome editing

Having established the accuracy, scalability, and sensitivity of GRIT-seq, we next sought to link sequence changes to their transcriptional consequences. We coupled GRIT-seq with prime editing to investigate the functional effects of disease-associated variants. To optimize editing efficiency, we compared three prime editor (PE3) delivery strategies: constitutive expression, transient transfection, and transient transfection followed by fluorescence-activated cell sorting (FACS) to enrich cells with high PE3 expression (**Extended Data Fig. 4a**). Transient transfection followed by FACS enrichment yielded the highest editing efficiency (**Extended Data Fig. 4b**). Transient delivery also reduced the potential of CRISPRi effects of the prime editor^14^ to confound transcriptional analyses. We therefore used transient transfection with a prime editor followed by FACS enrichment in subsequent experiments.

We started with characterizing variants in the *FMR1* promoter, where aberrant CpG methylation is causally linked to Fragile X syndrome (FXS). We designed 7 engineered pegRNA (epegRNA) and nicking guide RNA (ngRNA) pairs to introduce 4 mutations at previously identified transcription factor footprints^31,32^, 2 rare variants (rs922007219 and rs1222840333) associated with FXS^33^, and 1 unrelated noncoding variant as a negative control (**Extended Data Fig. 4c and Supplementary Table 1a)**. Previous luciferase reporter assays showed that disruption of each of the four footprints reduced *FMR1* promoter activity in rat PC12 cells^34^ and introduction of either rare variant^33^ reduced *FMR1* promoter activity in human HeLa cells. We transduced WTC11 iPSCs with lentiviral constructs coexpressing individual epegRNA/ngRNA pairs, a hygromycin resistance gene, and mCherry. Following hygromycin selection, we transiently transfected cells with PE3 and a GFP reporter and enriched for mCherry/GFP double-positive cells by FACS. Cells were cultured for seven days and then subjected to GRIT-seq using one genotyping amplicon per prime-editing experiment, along with expression probes targeting *FMR1* and two iPSC marker genes, *MYC* and *SOX2* (**Extended Data Fig. 4d)**.

Despite lower genotype recovery at this locus compared with the control locus due to high GC content and repetitive sequences complicating primer design and PCR amplification for genotyping **(Extended Data Fig. 4e)**, GRIT-seq identified the intended edits at four of the six targets at the FMR1 promoter, with no intended edits detected at footprints 1 and 4 **(Extended Data Fig. 4f)**. Using GRIT-seq, we found that the GGG-to-TTT substitution at footprint 3 significantly increased *FMR1* expression by 2.12-fold, whereas the same substitution at footprint 2 was associated with a smaller, non-significant increase (**Extended Data Fig. 4g**). Neither of the two rare promoter variants nor the negative control variant rs4444012, located on chromosome 10 outside accessible chromatin regions in iPSCs, was significantly associated with changes in *FMR1* expression (**Extended Data Fig. 4g**). These findings underscore the importance of evaluating variant effects at nucleotide resolution within their native genomic context.

### GRIT-seq resolves cell type-specific gene regulatory effects of disease-associated noncoding variants

Genome-wide association studies have identified disease-associated variants that map to cell-type-specific regulatory elements. For example, SCZ-associated variants are enriched in regulatory regions of excitatory neurons^35^. To test whether GRIT-seq could reveal cis-regulatory function of noncoding variants, we selected 5 SCZ-associated variants from CRISPRi screening-identified functional cis-regulatory elements (fCREs) affecting cell survival during neuronal differentiation^36^ along with one control variant. To identify genes regulated by these noncoding variants, we nominated 11 candidate target genes for expression profiling using GRIT-seq. These genes were chosen based on annotated chromatin interactions and their expression levels in neurons (**Supplementary Table 1b**)^36^. For each variant, we designed an epegRNA/ngRNA pair. 4 pairs were designed to convert the non-risk allele to the risk allele at homozygous non-risk allele loci in WTC11 iPSCs, and one pair was designed to convert the risk allele to the non-risk allele at a homozygous risk allele locus (**Supplementary Table 1b**). For the control variant rs4444012, which is located on a different chromosome from the other variants and does not overlap with open chromatin regions in either iPSCs or neurons, epegRNA/ngRNA was designed to convert alternative alleles to reference alleles. We pooled the guide pairs into a mCherry/hygromycin-expressing lentiviral library and transduced WTC11-iNgn2 iPSCs at a multiplicity of infection of 5. We then electroporated the cells with a plasmid encoding the prime editor (PE3) and a GFP reporter and selected GFP/mCherry double-positive cells. To assess variant effects across cell states, we performed GRIT-seq using iPSCs seven days after electroporation and neurons after 14 days of differentiation (**Fig. 3a**).

**Fig. 3.**
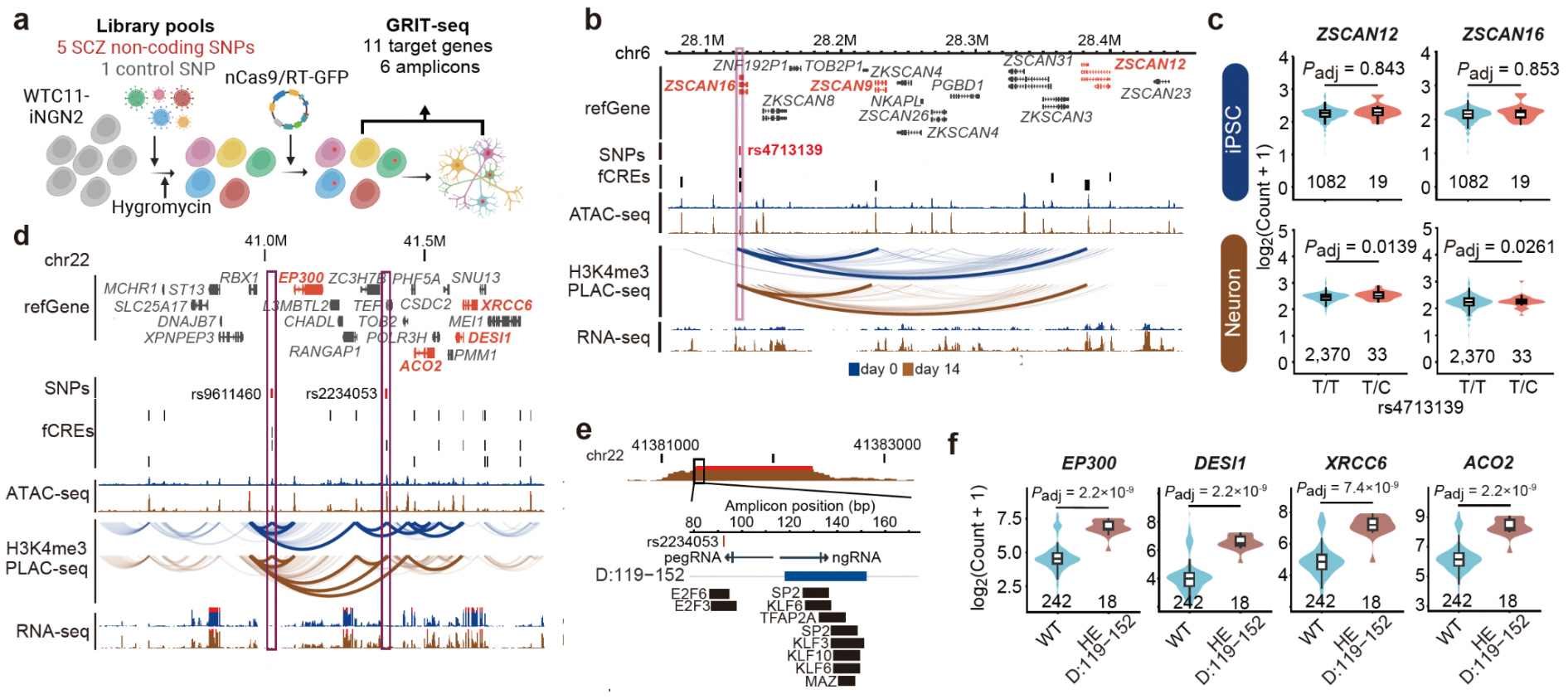
GRIT-seq resolves transcriptional effects of noncoding variants and indels. **a,** Schematic of pooled prime editing and joint single-cell expression profiling and genotyping in WTC11-iNgn2 iPSCs and derived neurons. **b,** Genomic context of rs4713139, showing RefSeq genes, functional cis-regulatory elements (fCREs), ATAC-seq, H3K4me3 PLAC-seq, and RNA-seq. **c**, *ZSCAN12* and *ZSCAN16* expression in unedited (T/T) and heterozygously edited (T/C) cells at rs4713139. **d,** Genomic context of rs9611460 and rs2234053, displayed as in b**. e,** Neuronal ATAC-seq signal at the rs2234053 locus (top) and positions of the SNP, pegRNA and ngRNA target sites, the D:119–152 deletion and HOMER-predicted transcription factor-binding motifs (bottom). **f,** Target gene *EP300*, *DESI1*, *XRCC6* and *ACO2* expression in wild-type (WT) neurons and neurons carrying the heterozygous (HE) D:119–152 deletion. c,f, Expression is shown as log₂(counts + 1). Violin plots show expression distributions; box plots indicate medians (center lines), interquartile ranges (boxes), and the most extreme observations within 1.5× the interquartile range of the box limits (whiskers). Numbers beneath each distribution indicate cell counts. *P* values were calculated using two-sided Wilcoxon rank-sum tests in c and f, with Benjamini–Hochberg correction.

We obtained expression profiles from 20,790 iPSCs and 34,728 iPSC-derived excitatory neurons. Of these, 15,493 iPSCs (74.5%) and 22,964 neurons (66.1%) also had genotyping reads (**Extended Data Fig. 5a, b**). We excluded two variants, rs9611460 and rs2234053, with fewer than 10 heterozygous edited cells detected (**Extended Data Fig. 5c**). Two of the three variants that passed this threshold significantly altered the expression of at least one candidate target gene, while the control variant (rs4444012) did not change any target gene expression (**Fig. 3b,c and Extended Data Fig. 6 and 7**). For rs4713139, heterozygous (T/C) neurons carrying one copy of the SCZ risk allele C expressed higher levels of the promoter-associated gene *ZSCAN16* and the distal gene *ZSCAN12* than unedited (T/T) neurons, whereas neither difference was detected in iPSCs (**Fig. 3b,c and Extended Data Fig. 7a**). Consistent with these findings, eQTL data from dopaminergic neurons, neuronal progenitor cells, and dorsolateral prefrontal cortex brain tissue showed that the rs4713139-C allele is associated with higher expression of *ZSCAN12* and *ZSCAN16* (**Supplementary Table 1c**)^37^. For rs1116734, cells carrying the SCZ risk allele C had higher *MARS2* expression in both iPSCs and neurons (**Extended Data Fig. 7b,c**). We further isolated individual edited clones to validate the effects of rs4713139 and rs1116734. For rs4713139, neurons derived from heterozygous (T/C) clones showed higher expression of *ZSCAN16* and *ZSCAN12* than neurons derived from unedited (T/T) clones (**Extended Data Fig. 7d**). For rs1116734, neurons derived from heterozygous (G/C) clones expressed higher levels of *MARS2* than neurons derived from unedited clones (G/G) (**Extended Data Fig. 7e**). Together, these results demonstrate that GRIT-seq can correctly detect the target genes whose expression is modulated by noncoding regulatory variants.

Our GRIT-seq analysis pipeline can also detect indels generated during prime editing, enabling us to assess their transcriptional consequences. In our design of pegRNA/ngRNA pair for rs2234053, the pegRNA- and ngRNA-directed nick sites were only 37 bp apart, which is closer than is typical for PE3-style designs and raises the likelihood that the two nicks produce double-strand breaks and indels^38^, providing an opportunity to test whether GRIT-seq could detect such byproducts. As expected, we identified four distinct indel events, each detected in more than ten cells at these two loci. At the rs2234053 locus, a recurrent deletion near the ngRNA target site (D:119-152; chr22:41,381,337–41,381,370, hg38) overlapped a neuronal ATAC-seq peak (**Fig. 3e**). Neurons carrying this heterozygous deletion showed increased expression of all four candidate target genes tested: *EP300*, *DESI1*, *XRCC6,* and *ACO2* (**Fig. 3f**). Motif analysis identified predicted binding motifs within the deleted region for several transcription factors expressed in neurons, including the repressor-associated factors *KLF3* and *KLF10*^39,40^ (**Fig. 3e**). At the rs9611460 locus, the pegRNA- and ngRNA-directed nick sites were 78 bp apart. However, the presence of short direct repeats near the ngRNA-directed nick site raised the possibility of microhomology-mediated deletion formation^41^. We identified three distinct indel events, each with more than 10 cells, but none was significantly associated with target gene expression changes (**Extended Data Fig. 8a and b**). Thus, GRIT-seq can recover transcriptional effects of indels, extending its utility beyond the characterization of intended genetic variants.

### GRIT-seq resolves functional heterogeneity among rare variants within the same gene

Disease-associated variants within the same gene may differ in their effects on gene function and downstream cellular processes. Characterizing these variants individually is therefore essential to distinguish shared consequences of gene disruption from variant-specific molecular phenotypes. To assess whether GRIT-seq could resolve such differences, we focused on *SETD1A*, a SCZ risk gene^42,43^ encoding a chromatin regulator with both catalytic^44^ and non-catalytic functions^45^. Rare loss-of-function variants have been identified at multiple sites in *SETD1A* in individuals with SCZ and other neurodevelopmental disorders^42^, but whether individual variants cause shared or distinct transcriptional programs in human neurons remains unclear. We selected 11 variants from patients with SCZ or other neurodevelopmental disorders (NDD)^42,43^ (**Fig. 4a**), of which 7 were classified as pathogenic, 1 had conflicting classifications of pathogenicity, and 3 were unclassified (**Supplementary Table 1d**). We also included 2 recurrent rare variants identified in healthy individuals^43^, 3 rare synonymous variants (one was annotated as likely benign and two not listed in ClinVar), and 2 previously characterized engineered frameshift variants^46^. We designed one epegRNA/ngRNA pair per variant and delivered the pooled guides into iPSCs WTC11-iNgn2 using lentiviral transduction at a multiplicity of infection of 5. Prime editing was induced by transient delivery of a PEmax plasmid, which increased editing efficiency relative to PE3 (**Extended Data Fig. 9a**). Sorted mCherry/GFP double-positive cells were differentiated into neurons and analyzed by GRIT-seq (**Fig. 4b**). To capture the diverse transcriptional consequences of individual *SETD1A* variants, we designed and synthesized a custom probe panel using the RAEFISH framework^47^ to target 3,000 genes, including genes relevant to brain development and neuronal function (**Extended Data Fig. 9b, c and Supplementary Table 2d)**, together with eight genotyping amplicons covering the selected variants.

**Fig. 4.**
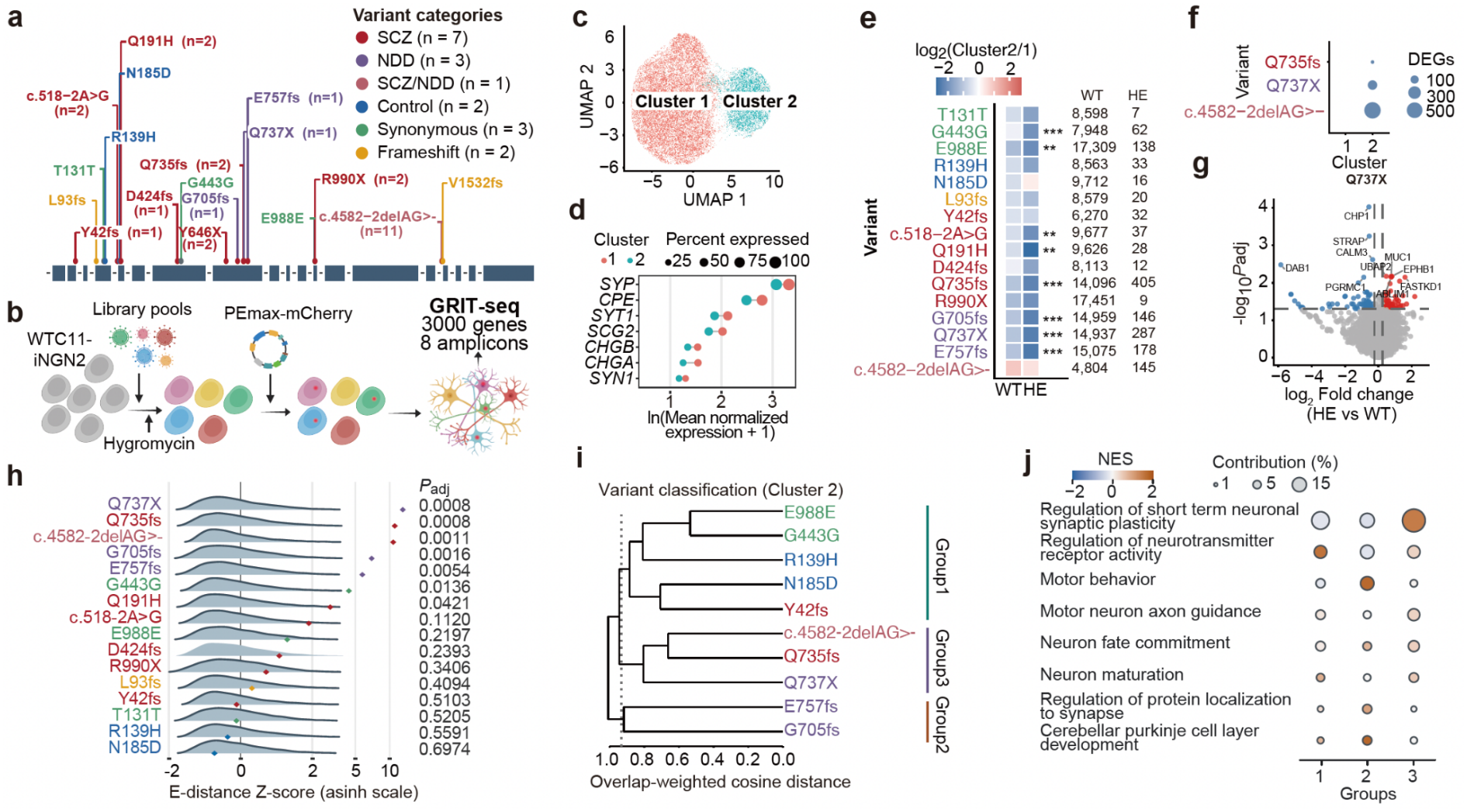
GRIT-seq resolves the transcriptional effects of *SETD1A* variants in human neurons. **a,** Positions and categories of the 18 *SETD1A* variants examined in this study. SCZ, schizophrenia; NDD, neurodevelopmental disorder. Control variants were identified in healthy individuals. **b,** Experimental workflow. WTC11-iNgn2 iPSCs were transduced with pooled guide libraries, transfected with PEmax–mCherry and differentiated into neurons. Genotypes and gene expression were jointly profiled using GRIT-seq with a panel targeting 3,000 genes and eight genotyping amplicons. **c,** Uniform manifold approximation and projection of neuronal transcriptomes. **d,** Expression of selected neuronal marker genes in each cluster. **e,** Distribution of wild-type (WT) and heterozygously edited (HE) cells between the two clusters for each variant. P values were calculated using two-sided Fisher’s exact tests and adjusted using the Benjamini–Hochberg method. *FDR < 0.05, **FDR < 0.01, ***FDR < 0.001. **f,** Numbers of differentially expressed genes (DEGs) between HE and WT cells for the indicated variants in each cluster. **g,** Volcano plot of differential expression between Q737X HE and WT cells in cluster 2. Red and blue indicate significantly upregulated and downregulated genes, respectively; selected genes are labeled. Dashed lines mark an adjusted *P* value of 0.05 and log₂ fold changes of ±0.25. **h,** Transcriptomic effects of *SETD1A* variants quantified by Z-scored E-distance between heterozygously edited and wild-type neurons across both clusters. Diamonds indicate observed Z-scores relative to null distributions generated from 10,000 permutations (shaded curves). Variants with more than five heterozygously edited cells were included. Z-scores are displayed on an inverse hyperbolic sine (asinh) scale. Benjamini–Hochberg-adjusted *P* values are shown on the right. **i,** Hierarchical clustering of variants based on overlap-weighted cosine distances in cluster 2. The vertical dashed line indicates the dendrogram cut used to define the three variant groups. **j,** Top biological processes contributing to the three groups identified in i.

We obtained targeted gene expression profiles from 25,553 cells, with a mean of 1,378 unique reads and 600 detected genes per cell (**Extended Data Fig. 9d)**. Aggregate expression measurements were correlated with reference RNA-seq profiles of iPSC-derived excitatory neurons (**Extended Data Fig. 9e**), supporting the concordance of probe-based expression measurements with RNA-seq. Gene expression analysis using the 3,000-gene panel from the GRIT-seq analysis showed that Ngn2-induced neurons uniformly resembled developing human brain neurons^48^ (**Extended Data Fig. 9f**). To further characterize transcriptional heterogeneity within unedited Ngn2-induced neurons, we performed a graph-based clustering analysis and identified two clusters, designated clusters 1 and 2, which can be visualized using UMAP (**Fig. 4c**). Cluster 1 showed higher expression of synaptic genes and higher maturation scores than cluster 2 when evaluated against a neuronal developmental reference^48^ (**Fig. 4d and Extended Data Fig. 9g**). Gene Ontology analysis further revealed enrichment of vesicle trafficking and regulated secretion pathways among genes upregulated in cluster 1 (**Extended Data Fig. 9h**). Together, these findings indicate two transcriptional states within Ngn2-induced neurons, with cluster 1 exhibiting features consistent with greater neuronal maturation.

Of the 18 *SETD1A* variants, 16 yielded the intended edit in at least one of the two clusters (**Extended Data Fig. 10a-c**). Edits corresponding to V1532fs and Y646X were undetected and removed from downstream analysis. Notably, consistent with previous prime editing results^9^, PE3b designs (used for the 7 variants whose intended edit was within 10 bp of the ngRNA PAM) were more likely than PE3 designs (used for the remaining 11 variants) to yield no detectable indels (**Extended Data Fig. 10d**).

We therefore focused on comparisons between wild-type and edited heterozygous cells, which account for most of the edited cells and is clinically relevant given *SETD1A* haploinsufficiency and the heterozygous state of the patient-associated variants. Incomplete allelic recovery could misclassify heterozygous cells as homozygous, disproportionately affecting analyses of the rare edited homozygous population. The much larger wild-type population is expected to be less affected by such contamination, supporting the robustness of comparisons between wild-type and edited heterozygous cells. To assess whether individual variants altered neuronal state representation, we compared the proportion of edited and wild-type cells assigned to each cluster. Edited cells were underrepresented in Cluster 2 for eight variants, including 3 NDDs-related variants (1 pathogenic, 1 conflicting, 1 unclassified), 3 SCZ variants (2 pathogenic, 1 unclassified), and 2 rare synonymous variants (1 likely benign, 1 unclassified) (**Fig. 4e**). We detected no significant differences in cluster proportions for the rare variants identified in healthy individuals (**Fig. 4e**). These findings suggest that a subset of *SETD1A* variants may alter neuronal developmental-state distributions.

To assess the transcriptional effects of individual *SETD1A* variants, we first compared edited heterozygous cells with wild-type cells within each neuronal cluster. For three variants (Q735fs, Q737X and c.4582-2delAG>-), genes meeting our differential expression criteria (FDR < 0.05 and |log₂ fold change| > 0.25) were detected exclusively in Cluster 2 (**Fig. 4f**). The recurrent variant c.4582-2delAG>-, associated with both SCZ and other NDDs, yielded the largest number of differentially expressed genes (**Extended Data Fig. 11a**). Gene set enrichment analysis of the c.4582-2delAG>- transcriptional profile revealed positive enrichment of gene sets related to the modulation of excitatory postsynaptic potentials and negative enrichment of gene sets related to axon injury responses and neuronal projection regeneration (**Extended Data Fig. 11b**). This pattern was consistent with previously reported upregulation of synaptic pathways and downregulation of axon development and guidance pathways^46,49^. For the previously uncharacterized Q737X variant, associated with NDDs, edited heterozygous neurons showed negative enrichment of gene sets related to synapse maturation, dendrite development and regulation of calcium-mediated signaling, alongside positive enrichment of gene sets related to neuronal maturation, cellular responses to calcium and postsynaptic density organization (**Fig. 4g and Extended Data Fig. 11c)**.

To quantify variant-associated transcriptomic perturbations, we compared the transcriptomes of edited heterozygous neurons with those of wild-type neurons using E-distance and permutation testing (**Fig. 4h**). Seven variants showed significant transcriptomic differences from wild type, comprising all three NDD-associated variants (Q737X, G705fs and E757fs), one variant associated with both NDD and SCZ (c.4582-2delAG>-), two SCZ-associated variants (Q735fs and Q191H) and one rare synonymous variant (G443G). The four NDD-associated variants exhibited higher E-distance Z-scores than the SCZ-only, synonymous and healthy individuals’ variants, indicating more pronounced transcriptomic perturbations (**Extended Data Fig. 12a**). Consistent with the cell proportion analysis, the significant transcriptomic perturbation associated with the synonymous variant G443G suggests that this variant may have functional consequences. Analysis within each neuronal cluster identified significant transcriptomic perturbations for four variants (c.4582-2delAG>-, Q737X, E757fs and Q735fs) in the less mature cluster 2, whereas no variants reached significance in cluster 1 (**Extended Data Fig. 12**). Together with the detection of differentially expressed genes exclusively in cluster 2, these findings suggest that *SETD1A* variants exert distinct transcriptomic effects that may be more pronounced in less mature neurons.

To investigate differences in the biological processes affected by *SETD1A* variants, we focused on neuronal pathways and clustered variants according to their normalized enrichment scores (NES) from gene set enrichment analysis (GSEA). This analysis resolved three groups in cluster 2: Group 1 comprised 2 recurrent rare variants identified in healthy individuals, two synonymous variants, and the SCZ-associated variant Y42fs; group 2 contained the NDD-associated variants E757fs and G705fs; and group 3 contained c.4582-2delAG>-, Q735fs, and Q737X, which showed pronounced transcriptomic perturbations (**Fig. 4i)**. Top processes contributing to these group-specific profiles included regulation of short-term neuronal synaptic plasticity, neurotransmitter receptor activity, axon guidance, neuronal maturation, and neuron fate commitment (**Fig. 4j**). Group 3, which included c.4582-2delAG>-, showed the strongest positive enrichment for regulation of short-term neuronal synaptic plasticity (**Fig. 4j**). Previous studies reported altered short-term synaptic plasticity in neurons carrying c.4582-2delAG>-, and contrasting synaptic phenotypes for c.4582-2delAG>- and Y42fs, which was assigned to group 1 in our analysis^49^. Together, these results demonstrate that GRIT-seq resolves functional heterogeneity among variants within the same gene, revealing distinct effects of *SETD1A* variants on neuronal transcriptional programs.

## Discussion

Connecting genetic variation to its transcriptional consequences requires methods that resolve both genotype and cellular state. Here, we developed GRIT-seq, a single-cell assay that jointly measures genotyping and gene expression. By integrating glyoxal fixation, restriction enzyme digestion within droplets, and T7-mediated linear amplification, GRIT-seq adapts a standard ddPCR platform for linked genotype–expression profiling with customizable panels of genomic variants and gene transcripts tailored to specific biological questions. GRIT-seq can be combined with a diverse set of genome-editing strategies. Together with a fast and robust computational pipeline for genotype assignment, this framework enables analysis of the transcriptional consequences of common and rare variants, as well as unintended indels.

Preserving the linkage between genomic amplicons and cell barcodes was a central technical challenge in developing GRIT-seq. PCR-associated chimera formation has also been implicated in erroneous barcode–target associations in single-cell genotyping and Perturb-seq workflows^50–52^. Our initial nested-PCR implementation recovered genotyping products but showed poor concordance with independently assigned cell identities. This problem may be exacerbated with small genomic panels, for which additional PCR cycles may be needed to generate sufficient material for downstream analysis, increasing the risk of recombination that disrupts genotype–barcode linkage. Incorporating T7-mediated in vitro transcription reduced the need for subsequent PCR amplification and substantially improved concordance, consistent with the observed reduction in barcode–genotype reassortment after droplet breakage. Conversion of genotyping products into RNA, followed by removal of the DNA templates, also separates these products from the probe-derived expression library. Because the genotyping and expression libraries share a common 5′ barcode-associated sequence, residual expression-library DNA could potentially undergo single-primer extension during subsequent genotyping amplification. Removing this DNA may therefore limit the formation of unintended extension products that could participate in template switching and compromise barcode–genotype linkage^53^. Restriction enzyme digestion within droplets further improved amplicon recovery and heterozygous genotype calling, highlighting the importance of genomic template accessibility. Together, these improvements may be particularly useful when template availability is limited, or amplification is inefficient, necessitating extensive PCR, as in experiments with small genotyping panels, low cell inputs, or challenging target regions with high GC content or low sequence complexity.

GRIT-seq will be useful for analyzing naturally occurring variants in donor-derived cells or primary samples, linking genetic heterogeneity to gene expression changes. These applications would require optimization for the relevant loci and sample types; moreover, associations involving naturally occurring variants would need to be interpreted in the context of linked variants and differences in genetic background. Although we coupled GRIT-seq with prime editing in this study, its direct measurement of genomic variants makes the approach potentially applicable to other genome-editing strategies, including base editing and CRISPR–Cas9-mediated mutagenesis. By resolving actual editing outcomes rather than inferring genotype from guide identity, GRIT-seq could distinguish intended substitutions, bystander edits and indels and link these outcomes to their transcriptional consequences. Further, in our study, because editing was introduced at the iPSC stage, the observed neuronal phenotypes may reflect effects accumulated during differentiation as well as effects within neurons. Introducing edits at defined developmental stages would help distinguish these contributions. While our study focused on defined cell populations, GRIT-seq could also be extended to heterogeneous tissues to resolve cell-type-specific effects of genetic variations. Such applications would require expression panels that distinguish the relevant cell types alongside genes reporting variant-associated effects.

The noncoding variant experiments further illustrate the importance of cellular context in interpreting regulatory effects. Several SCZ-associated variants exhibited differential effects on gene expression between iPSCs and neurons. Introducing defined sequence changes at endogenous loci complements association-based approaches, such as eQTL mapping and MPRAs, by enabling direct experimental evaluation of nominated variants and target genes in a context-dependent manner.

Extending the GRIT-seq gene expression panel to 3,000 genes enabled more detailed characterization of the transcriptional consequences of *SETD1A* variants. We observed variant-specific effects on both cell state representation and gene expression changes. The three variants identified exclusively in individuals with NDDs were associated with a shift towards the state exhibiting a stronger neuronal maturation signature, suggesting altered developmental progression, which is consistent with previous reports of accelerated neurogenesis following *SETD1A* haploinsufficiency^54^. The recurrent c.4582-2delAG>- SCZ variant yielded the largest set of differentially expressed genes, while several NDD-associated variants showed more pronounced transcriptional effects than the SCZ-associated variants examined. These findings suggest that some NDD-associated variants may exert stronger effects on neuronal transcriptional programs, potentially contributing to their earlier clinical manifestations. GRIT-seq thus reveals how variants within the same gene differ in their transcriptional effects, providing a framework for investigating the molecular basis of distinct clinical presentations.

Despite these advances, GRIT-seq remains subject to locus-dependent genotype recovery and allelic dropout, challenges common to single-cell genotyping approaches. Challenging sequence contexts, exemplified by the GC-rich FMR1 promoter, can limit the number of informative cells. Allelic dropout also remains a source of error, particularly when distinguishing rare homozygous genotypes from a larger heterozygous population. Rare homozygous calls therefore warrant careful interpretation and independent validation where possible. In addition, building on the probe-design strategy adapted from RAEFISH^47^ and our implementation of a 3,000-gene panel, further expansion of expression coverage could capture a broader range of variant-associated responses, including those beyond predefined pathways. However, panel design should balance profiling breadth with measurement depth, particularly when detecting subtle expression changes. Focused panels may therefore be preferable when sensitive quantification of specific transcriptional responses is the primary goal.

In summary, GRIT-seq combines direct single-cell genotyping with customizable expression profiling to resolve the effects of coding and regulatory variants on gene expression and cell state, providing a flexible framework for studying disease-associated variation.

## Acknowledgments

We thank Siyuan Wang at Yale University for providing code for probe design and for helpful discussions on probe synthesis. This work was supported by the Laboratory for Genomic Research Innovation Award D33122W (to Yin Shen), Larry L. Hillblom Foundation Postdoctoral Fellowship 2023-A-013-FEL (to Han Yang), the National Institutes of Health (NIH) grants AG079557 and AG079291 (to Yin Shen), and NIH K99/R00 grant K99MH141253 (to Han Yang). Sequencing was performed at the UCSF CAT, supported by UCSF PBBR, RRP IMIA, and NIH 1S10OD028511-01 grants. Cell sorting was performed at the UCSF Helen Diller Family Comprehensive Cancer Center Laboratory for Cell Analysis (LCA), supported by NIH grant P30CA082103. This work was made possible in part by the Center for Advanced Technology at UCSF.

## Author contributions

Y.S. and H.Y. conceived the study. Y.S. supervised the study. H.Y. developed GRIT-seq and performed the GRIT-seq experiments. H.Y. and W.W. generated iPSC-derived neurons. H.Y. and J.Z. generated the SETD1A plasmid pools, synthesized probes and performed validation experiments for noncoding variants. YF.S. generated the plasmid pools for the noncoding variant and FMR1 experiments. H.Y., J.G. and C.B. optimized the fixation protocol for GRIT-seq. H.Y. and Z.Y. prepared the sequencing libraries and performed sequencing. H.Y. and X.C. jointly developed the GRIT-seq computational pipeline. X.C. designed the workflow architecture, implemented the end-to-end pipeline and optimized the codebase. H.Y. and X.C. performed computational analyses and interpreted the data under the supervision of Y.S. H.Y., X.C. and Y.S. wrote the manuscript with input from all other authors.

## Materials and Methods

### Ethics statement

Human iPSC lines from healthy donors, previously collected and stored at UCSF, were used in the study. The study is exempt from continuing UCSF institutional review board review and approval and is also exempt from federal regulations (exemption number E4) based on the following: “45CFR 46.101.(b)(4): research involving the collection or study of existing data, documents, records, pathological specimens, or diagnostic specimens, if these sources are publicly available or if the information is recorded by the investigator in such a manner that subjects cannot be identified, directly or through identifiers linked to the subjects”.

### Cell culture and neuronal differentiation

Human iPSC line WTC11 carrying a doxycycline inducible Ngn2 transgene was used for prime editing experiments^55^. The WTC11-iNgn2 line stably expressing PE2 from the CLYBL locus was generated previously^36^. iPSCs were maintained on Matrigel-coated plates (354277, Corning) in mTeSR Plus medium (100-0276, STEMCELL Technologies), with the medium replaced every 2 days. Cells were dissociated using Accutase (07922, STEMCELL Technologies) and replated in mTeSR Plus medium supplemented with 10 μM ROCK inhibitor Y-27632 (72302, STEMCELL Technologies). Human embryonic kidney (HEK) 293T cells were maintained in Dulbecco’s modified Eagle’s medium (11995065, Gibco) supplemented with 10% fetal bovine serum (FBS-500, CPS Serum) and passaged using trypsin–EDTA (25200072, Gibco). All cells were cultured at 37 °C with 5% CO₂ and routinely tested for mycoplasma contamination using the MycoAlert Mycoplasma Detection Kit (LT07-218, Lonza).

### Design of expression probes

For probe design, we followed the original HyPR-seq pipeline^25^ to design 5′ and 3′ initiation probes using default parameters, with two to three probe pairs per target. All probes were ordered from Integrated DNA Technologies; 5′ initiation probes were ordered with 5′ phosphorylation, whereas 3′ initiation probes were unphosphorylated.

For the SETD1A experiments, a 3,000-gene panel was assembled from genes differentially expressed in at least two of four SETD1A datasets (GSE278808, GSE180648, GSE237165 and GSE293325; adjusted P < 0.05), genes in neuronal or brain-related GO biological processes enriched in at least two comparisons (adjusted P < 0.05), and the KEGG neuroactive ligand–receptor interaction pathway. Candidates were filtered by expression in day-14 iPSC-derived neurons (TPM ≥ 5), supplemented with additional selected genes and filtered to exclude highly expressed genes (TPM > 1,000). Probes were designed using a pipeline adapted from RAEFISH^47^ with GENCODE v47 transcripts and ENCODE WTC11 RNA-seq data (ENCFF058SJS)^56^. Split-probe pairs comprised two 25-nt hybridization arms separated by a 2-nt gap and were filtered for thermodynamic properties, sequence complexity and gene specificity. Up to two non-overlapping pairs were selected per gene, prioritizing isoform coverage. Additional designs were derived from the 10x Genomics Chromium Human Transcriptome Probe Set v2.0.0 when needed. Probe pools were synthesized by Twist Bioscience.

### Genotyping primer synthesis and pooling

Genotyping primers were designed using GRCh38 sequences flanking each target variant to generate 250–350-bp amplicons. Candidates were filtered by primer length, melting temperature, GC content and genomic specificity using BLASTN-short. Primer pairs overlapping the target variant, producing amplicons containing relevant restriction sites in either the unedited or edited sequence, or exhibiting excessive 3′-end complementarity within the pool were excluded, accounting for the cell line’s genetic background. Forward primers were appended with a T7 promoter-containing sequence. Genotyping primers were synthesized by IDT and pooled in equimolar amounts.

### GRIT-seq sample preparation and gene expression library construction

iPSCs and iPSC-derived neurons were dissociated with Accutase, washed and fixed in glyoxal fixation solution for 7 min at room temperature. Cells were permeabilized in 70% ethanol for 10 min at 4 °C and hybridized overnight at 37 °C with 5′ and 3′ probes. Following washing, cells were sequentially incubated with pre-annealed B1H1 hairpin and readout oligonucleotides for 1 h each at 37 °C, as previously described^25^. Ligation was performed with T4 DNA ligase for 1 h at room temperature. Cells were then combined with barcoded HyPR-seq beads, PCR master mix, the selected restriction enzyme, a barcode primer and pooled genotyping primers. Droplets were generated using a QX200 Droplet Generator (Bio-Rad), exposed to ultraviolet light for 5 min and subjected to PCR amplification. Emulsions were pooled and broken with 1H,1H,2H,2H-perfluoro-1-octanol. Recovered products were treated with exonuclease I, purified using 1.5× AMPure beads and quantified using a Qubit fluorometer.

### GRIT-seq genotyping library enrichment and preparation

Barcoded DNA products of approximately 250–500 bp were size-selected from expression libraries, purified with AMPure beads and subjected to overnight in vitro transcription. Residual DNA was removed with TURBO DNase, followed by reverse transcription and template switching. Purified cDNA was amplified using KAPA polymerase master mix and indexing primers. Libraries were purified with 1× AMPure beads and sequenced on a NextSeq instrument using P1 or P4 XLEAP-SBS reagent kits.

### GRIT-seq analysis pipelines

The GRIT-seq pipeline (v.1.8) was implemented as a Snakemake workflow (v.7.32.4 or later)^57,58^ with three run modes for transcriptome-only analysis, genotyping analysis or joint analysis. For transcriptome analysis, reads were filtered with fastp^591^, cell barcodes and UMIs were extracted with UMI-tools, and probe reads were aligned with Bowtie2 (v2.5.4)^59^. UMIs were grouped using the directional method with a Hamming distance of 1. The original HyPR-seq barcode-collapsing step was reimplemented using a sparse matrix to calculate shared-molecule counts. Probe counting and lineage assignment followed the original HyPR-seq workflow^25^. For genotyping analysis, paired-end amplicon reads were trimmed using fastp (v1.0.1), aligned to the amplicon reference using BWA-MEM (v0.7.19)^60^, and filtered and name-sorted using SAMtools (v1.22.1)^61^. Custom Rust code processed read pairs and identified variants and callable intervals. When matched transcriptome data were available, transcriptome singleton labels were used to select genotyping barcode cutoffs. After quality filtering, genotype posteriors were calculated from the read counts of the two most abundant alleles using binomial likelihoods and uniform priors over the states allowed by amplicon copy number. A genotype was reported when its posterior probability exceeded 0.9 and was more than 0.5 higher than the next most probable state. Per-read processing and all four genotype-calling steps were implemented in Rust (v1.88.0). The workflow can be run locally or on SGE and SLURM clusters.

For the noncoding variant and SETD1A screens, we applied an additional allele-level filter to assess genotype stability across sequencing depths. Using cells with ≥100 usable amplicon read pairs per site, we performed hypergeometric subsampling to compare genotype posterior probabilities at depths of 10 and 80 read pairs. Alleles were retained if genotype support decreased by no more than 20% with increasing sequencing depth. Genotypes containing alleles that failed this criterion or could not be evaluated were marked as unassigned.

### Benchmarking the accuracy and computational efficiency of the GRIT-seq analysis pipeline

To evaluate genotyping accuracy across cell line proportions, we processed defined mixtures of WTC11 and KOLF2.1J iPSCs at 1:1, 1:10, 1:100, and 1:1000 ratios using a shared amplicon panel. Cell identities were defined using corresponding expression probes targeting eGFP in WTC11 cells and mCherry in KOLF2.1J cells. Cells were classified as WTC11 or KOLF2.1J according to their predominant reporter probe expression ratios. Three KOLF2.1J-specific SNP genotypes (rs209373, rs7922621, and rs6499548) were evaluated. The expected donor-line genotypes at these three loci defined the ground-truth labels for each cell-SNP pair.

GRIT-seq was compared with GATK HaplotypeCaller (v4.2.3.0)^62^ and CRISPResso2 (v.2.3.3)^30^ using the same cell-barcode-tagged amplicon data. HaplotypeCaller was run without a max read threshold per cell and using diploid ploidy. At covered positions, missing variant records with DP > 10 were defined as homozygous reference. CRISPResso2 (v.2.3.3) was run on soft-clip-trimmed reads. For the full benchmark, the same calling rules were applied to per-cell pileups. Bases with quality scores < 10 were excluded; two-copy loci were called wild type, heterozygous, or homozygous alternative at alternative-allele fractions of 0.2 and 0.8, and the one-copy locus was called alternative at a fraction of 0.5. GRIT-seq posterior calls were converted to the three reference classes only when both alleles matched the expected SNP allele. All quality-control labels, posterior abstentions, and unexpected alleles were treated as no-calls for each method. 95% confidence intervals were calculated by bootstrap resampling of cells, using 2000 resamples for mean metrics.

Runtime was evaluated separately for the genotyping and transcriptome branches on an SGE cluster. Genotyping runtime was measured using nested subsets of 200, 500, 1000, 2000, 5000, and all 17,487 cell barcodes from our largest screen. Shared preprocessing steps were timed once and reported separately from caller-specific steps. For the transcriptome branch, GRIT-seq and the original HyPR-seq implementation were run as paired jobs on the same node, with three replicates at each cell-number point. Wall time and CPU time, including all child processes, were recorded for each stage together.

### Prime editing guide design and guide plasmid construction

PegRNAs targeting FMR1 and disease-associated common variants were designed using DeepPrime^63^, whereas pegRNAs targeting SETD1A were designed using PRIDICT 2.0^64^. For both tools, the top-ranked designs were selected using default parameters. For PE3b, ngRNAs were selected such that the intended edit overlapped the PAM-proximal 10-nt seed region. A 5′ guanine was added to spacers that did not begin with G to support U6-driven transcription. Designs containing internal BsmBI recognition sites (GAGACG or CGTCTC) or five consecutive thymidines were redesigned.

Individual pegRNA/ngRNA constructs for the FMR1 promoter and disease-associated common variants were generated as previously described^2^. Paired spacer oligonucleotides were annealed and ligated, together with oligonucleotides encoding the pegRNA extension and evopreQ1 motif, into a BsmBI-digested, mCherry-expressing acceptor vector. The resulting plasmids were digested with BsmBI-v2 (R0739L, New England Biolabs) and ligated to a fragment containing the tracrRNA(E/F) scaffold and human U6 promoter to generate pegRNA/ngRNA coexpression constructs.

Pooled guide libraries for the SETD1A experiment were constructed as previously described^14^. We used the following template to link these component sequences: 5’-CTTGGAGAAAAGCCTTGTTT[ngRNA-spacer]GTTTAGAGACG[5nt-random-sequence]CGTCTCACACC[pegRNA-spacer]GTTTTAGAGCTAGAAATAGCAAGTTAAAATAAGGCTAGTCCGTTATCAACTTGAAAAAGTGGCACCGAGTCGGTGC[pegRNA extension]CCTAACACCGCGGTTC-3’. Library oligonucleotides were synthesized by Twist Bioscience and amplified by emulsion PCR to limit recombination between similar sequences following the previous protocol^14^. Products were pooled, recovered using the previously described emulsion cleanup procedure^14^ and purified using the QIAquick PCR Purification Kit (28104, Qiagen), followed by exonuclease I treatment and 1× AMPure XP bead purification. Purified products were inserted into BsmBI-digested lentiV2-mU6-evopreQ1 with GFP reporter by Gibson assembly and electroporated into Endura electrocompetent Escherichia coli, maintaining approximately 4,000 colonies per library oligonucleotide. The plasmid pool was subsequently digested with BsmBI, gel-purified, and ligated to a fragment containing the sgRNA scaffold and human U6 promoter. Following a second transformation and expansion at the same coverage, the final library was isolated using the QIAGEN Plasmid Plus Maxi Kit (12963, Qiagen).

### Lentiviral delivery and titer

To produce the lentiviral library, we used our previously described method^14^. Briefly, 5 μg of plasmid library, with 3 μg of psPAX (Addgene, 12260) and 1 μg of pMD2.G (Addgene, 12259) packaging plasmids were cotransfected into 8 million HEK293T cells in a 10-cm dish supplemented with 36 μL PolyJet (SignaGen Laboratories, SL100688). The medium was replaced 12 hours after transfection and harvested every 24 hours thereafter for a total of three harvests. Harvested viral medium was filtered through a Millex-HV 0.45 μm polyvinylidene difluoride filter (Millipore, SLHV033RS) and further concentrated via centrifugation using Ultra-15 centrifugal filter units (Amicon, UFC910008).

Lentiviral titers were determined by TaqMan-based quantitative PCR (qPCR) targeting the woodchuck hepatitis virus post-transcriptional regulatory element (WPRE). Infected cells were dissociated using Accutase (Fisher Scientific, AT104-500) and washed once with PBS. Genomic DNA was extracted using the Wizard SV Genomic DNA Purification Kit (Promega, A2360). qPCR was performed using TaqMan Genotyping Master Mix (Thermo Fisher Scientific, 4371357), with a WPRE-containing plasmid used to generate a standard curve.

### Prime editing delivery and fluorescence-activated cell sorting

iPSCs were transduced with lentiviral vectors encoding individual pegRNA/ngRNA pairs or pooled guide libraries in medium containing 8 µg ml⁻¹ polybrene. Spinoculation was performed at 1,000 × g for 1 h at 30 °C. The virus-containing medium was replaced with fresh culture medium the following day, and hygromycin selection (200 μg/ml; Gibco, 10687010) was initiated 2 days after transduction. Cells were selected for 1 week and allowed to recover for 3 days before electroporation.

Electroporation was performed using the Human Stem Cell Nucleofector Kit 1 (VPH5012, Lonza) and a Nucleofector 2b Device, using 10 µg of PE2–GFP or PEmax–mCherry plasmid per reaction. Cells were replated in six-well plates and allowed to recover for 2 days. GFP/mCherry double-positive cells were isolated using a BD FACSAria Fusion cell sorter to enrich cells expressing both the guide construct and prime editor.

### Generation and expression analysis of edited clones

Clonal iPSC lines were generated as previously described^2^. Two million WTC11-iNgn2 iPSCs were transfected with 5 µg of an epegRNA/ngRNA plasmid and 5 µg of a GFP-marked nCas9–RT expression plasmid using the P3 Primary Cell 4D-Nucleofector X Kit (Lonza, V4LP-3002). Two days after transfection, GFP⁺/mCherry⁺ cells were sorted into Matrigel-coated 96-well plates using a FACSAria II cell sorter (BD Biosciences). After two weeks, clonal genotypes were verified by PCR and Sanger sequencing. Target gene expression was assessed in excitatory neurons differentiated from WTC11-derived iPSC clones carrying the desired edits or wild-type controls. Total RNA was extracted using the RNeasy Plus Mini Kit (Qiagen, 74034) and reverse-transcribed using the iScript cDNA Synthesis Kit (Bio-Rad, 1708891).

### Probe synthesis for transcriptome detection

The 3,000-gene oligo pool was synthesized by Twist Bioscience and amplified using a modified published workflow^47,65–67^ comprising PCR amplification, T7 in vitro transcription, reverse transcription, alkaline hydrolysis and probe purification. RNA intermediates and final probes were purified using homemade beads to improve recovery of short nucleic acid fragments.

### Gene expression and neuronal-state analyses

Gene expression count matrices were restricted to singleton barcodes for downstream analysis. All expression analyses were performed in R (v4.5.3) with Seurat (v5.5.1) and SeuratObject (v5.4.0)^68,69^. Low-quality cells were removed (nFeature_RNA < 200, nCount_RNA < 500) and counts were log-normalized, followed by variable feature selection, scaling, and principal-component analysis. PC1 captured library depth and was excluded; the remaining components were used for shared-nearest-neighbor graph construction, Louvain clustering, and UMAP visualization^70^. Cluster marker genes were identified by Wilcoxon rank-sum test (Seurat ‘FindAllMarkers’, Bonferroni-adjusted P), and clusters were assigned to neuronal states using canonical markers of different neuronal cell states. Genotype-resolved expression was assessed by joining per-cell edit calls to the gene expression counts by cell barcode and comparing edited versus wild-type cells. Plots were generated with ggplot2 (v4.0.3.).

### Differential expression analyses

Per-cell genotype calls from the genotyping library were joined to the gene expression object by cell barcode. For FMR1 and common variants prime-editing experiment, gene expression barcodes were restricted to singletons, and transcriptional doublets were removed with scDblFinder^71^ on the gene expression counts, retaining cells classified as singlets. For each prime-editing target, expression of selected target genes was compared between wild-type (WT) and heterozygously edited (HE) cells for autosomal variants and between WT and hemizygously edited cells for X-linked variants using two-sided Wilcoxon rank-sum tests on log-normalized counts. *P* values were adjusted using the Benjamini–Hochberg, and differences with FDR < 0.05 were considered statistically significant. For the SETD1A experiment, cells were labeled WT and HE. For each target, differential expression was tested between HE and WT using Seurat ‘FindMarkers’ with the MAST hurdle model (MAST v1.32.0^72^) on log-normalized counts (R v4.4.3, Seurat v5.5.1). Tests were run on all genotyped cells and separately within each transcriptional cluster. Genes detected in at least 10% of cells in either group were retained. *P* values were adjusted by the Benjamini-Hochberg procedure within each comparison, and genes with FDR < 0.05 and |log2 fold change| > 0.25 were considered differentially expressed.

We performed an E-test to compare the transcriptomic profiles of HE and WT cells^73^. Analyses were performed on pooled all cells and within each cluster separately. For each variant with more than five HE cells, energy distance was calculated as twice the mean squared Euclidean distance between groups minus the sum of the two within-group means, excluding self-pairs from each within-group mean. We estimated one-sided *P* values from 10,000 HE/WT label permutations that preserved group sizes and applied Benjamini–Hochberg correction across variants separately for each analysis. For visualization, we converted observed and permuted E-distances to z-scores using the mean and standard deviation of the 10,000 permuted E-distances for each variant within each cell population (all cells, cluster 1, or cluster 2). Permutation *P* values were calculated from the original E-distances.

### Mapping to developmental brain states

Query cells were projected onto the Bhaduri et al. developmental human whole-brain atlas^48^ (∼692,000 cells) using Seurat’s reference-mapping workflow (Seurat v5.5.1^69^). Since our gene expression library measures a targeted 3,000-gene panel, both objects were restricted to the 2,918 shared genes. To make anchor finding tractable, the atlas was subsampled by leverage score to 50,000 cells (‘SketchData’); the reference PCA (30 components) and UMAP model were learned on this sketch, and the remaining atlas cells were projected back with ‘ProjectUMAP’ for display. Anchors were found with ‘FindTransferAnchors’ and ‘MapQuery’ transferred atlas cell-type labels and placed each query cell in the reference UMAP. For each query cell, the 30 nearest reference neurons in the shared PCA space (first 20 components,‘RANN::nn2’) were used to compute an inverse-distance-weighted mean reference age, together with a weighted consensus reference cluster and its entropy.

### Pathway, regulatory annotation and prediction analyses

Pathway analyses used the pre-ranked GSEA framework described above^74^ (fgsea v1.32.4). Gene sets were obtained from MSigDB (v2026.1.Hs). Genome sequence (hg38) and annotation (GENCODE release 38) were obtained from UCSC and GENCODE, respectively. Noncoding variants were annotated with their positions relative to the target-gene transcription start site.

### Statistical analysis

All analyses were performed in R (v4.5.3 and v4.4.3). Two-group comparisons used two-sided Wilcoxon rank-sum tests and categorical composition two-sided Fisher’s exact tests; single-cell differential expression used MAST within Seurat. All tests were two-sided, except for the E-distance permutation test, which used one-sided P values. Unless otherwise stated, multiple testing was controlled using the Benjamini–Hochberg procedure, with significance defined as FDR < 0.05; cluster marker tests used Seurat’s default Bonferroni-adjusted *P* values. Random seeds were fixed for all stochastic steps. The developmental human brain reference atlas is publicly available from the UCSC Cell Browser (https://cells.ucsc.edu/?ds=dev-brain-regions).

## References

1. GTEx Consortium. The GTEx Consortium atlas of genetic regulatory effects across human tissues. Science 369, 1318–1330 (2020).

2. Yang, X. et al. Functional characterization of Alzheimer’s disease genetic variants in microglia. Nat. Genet. 55, 1735–1744 (2023).

3. Agarwal, V. et al. Massively parallel characterization of transcriptional regulatory elements. Nature 639, 411–420 (2025).

4. Deng, C. et al. Massively parallel characterization of regulatory elements in the developing human cortex. Science 384, eadh0559 (2024).

5. Ren, X. et al. CRISPR tiling deletion screens reveal functional enhancers and allelic compensation effects (ACE) on SIN3A transcription. Nat. Commun. 17, 4396 (2026).

6. Yao, D. et al. Multicenter integrated analysis of noncoding CRISPRi screens. Nat. Methods 21, 723–734 (2024).

7. Alda-Catalinas, C. et al. Mapping the functional impact of non-coding regulatory elements in primary T cells through single-cell CRISPR screens. Genome Biol. 25, 42 (2024).

8. Gasperini, M. et al. A genome-wide framework for mapping gene regulation via cellular genetic screens. Cell 176, 377–390.e19 (2019).

9. Anzalone, A. V. et al. Search-and-replace genome editing without double-strand breaks or donor DNA. Nature 576, 149–157 (2019).

10. Komor, A. C., Kim, Y. B., Packer, M. S., Zuris, J. A. & Liu, D. R. Programmable editing of a target base in genomic DNA without double-stranded DNA cleavage. Nature 533, 420–424 (2016).

11. Cirincione, A. et al. A benchmarked, high-efficiency prime editing platform for multiplexed dropout screening. Nat Methods 22, 92–101 (2025).

12. Belli, O., Karava, K., Farouni, R. & Platt, R. J. Multimodal scanning of genetic variants with base and prime editing. Nat. Biotechnol. 1–13 (2024).

13. Hanna, R. E., et al. Massively parallel assessment of human variants with base editor screens. Cell 184, 1064-1080.e20 (2021).

14. Ren, X. et al. High-throughput PRIME-editing screens identify functional DNA variants in the human genome. Mol Cell 83, 4633-4645.e9 (2023).

15. Baglaenko, Y. et al. Precisely defining disease variant effects in CRISPR-edited single cells. Nature 646, 117–125 (2025).

16. Zachariadis, V., Cheng, H., Andrews, N. & Enge, M. A highly scalable method for joint whole-genome sequencing and gene-expression profiling of single cells. Mol. Cell 80, 541–553.e5 (2020).

17. Macaulay, I. C. et al. G&T-seq: parallel sequencing of single-cell genomes and transcriptomes. Nat. Methods 12, 519–522 (2015).

18. Olsen, T. R. et al. Scalable co-sequencing of RNA and DNA from individual nuclei. Nat. Methods 22, 477–487 (2025).

19. Nam, A. S. et al. Somatic mutations and cell identity linked by Genotyping of Transcriptomes. Nature 571, 355–360 (2019).

20. Blattman, S. B. et al. Scalable genotyping in fixed transcriptomes resolves clonal heterogeneity via single-cell sequencing. bioRxiv 2026.04.11.717967 Preprint at 10.64898/2026.04.11.717967 (2026).

21. Izzo, F. et al. Mapping genotypes to chromatin accessibility profiles in single cells. Nature 1–9 (2024).

22. Lindenhofer, D. et al. Functional phenotyping of genomic variants using joint multiomic single-cell DNA-RNA sequencing. Nat. Methods 22, 2032–2041 (2025).

23. Yuan, D. J. et al. Genotype-to-phenotype mapping of somatic clonal mosaicism via single-cell co-capture of DNA mutations and mRNA transcripts. Cancer Discov. 16, 721–739 (2026).

24. Liu, K. et al. Sensitive Transcriptomics and Genotyping reveals function of genetic variants in immunity. bioRxiv Preprint at 10.1101/2025.03.12.642879 (2025).

25. Marshall, J. L. et al. HyPR-seq: Single-cell quantification of chosen RNAs via hybridization and sequencing of DNA probes. Proc. Natl. Acad. Sci. U. S. A. 117, 33404–33413 (2020).

26. Cui, X. et al. Comparative characterization of human accelerated regions in neurons. Nature 640, 991–999 (2025).

27. Vázquez, R. & Steinberg, M. L. Enhancement of PCRs by partial restriction digestion of genomic templates. Biotechniques 26, 91–95 (1999).

28. Van der Auwera, G. A. et al. From FastQ data to high confidence variant calls: the Genome Analysis Toolkit best practices pipeline. Curr. Protoc. Bioinformatics 43, 11.10.1–11.10.33 (2013).

29. Cooper, S. E. et al. scSNV-seq: high-throughput phenotyping of single nucleotide variants by coupled single-cell genotyping and transcriptomics. Genome Biol. 25, 20 (2024).

30. Clement, K. et al. CRISPResso2 provides accurate and rapid genome editing sequence analysis. Nat. Biotechnol. 37, 224–226 (2019).

31. Drouin, R. et al. Structural and functional characterization of the human FMR1 promoter reveals similarities with the hnRNP-A2 promoter region. Hum. Mol. Genet. 6, 2051–2060 (1997).

32. Schwemmle, S. et al. Characterization of FMR1 promoter elements by in vivo-footprinting analysis. Am. J. Hum. Genet. 60, 1354–1362 (1997).

33. Collins, S. C. et al. Identification of novel FMR1 variants by massively parallel sequencing in developmentally delayed males. Am. J. Med. Genet. A 152A, 2512–2520 (2010).

34. Kumari, D. & Usdin, K. Interaction of the transcription factors USF1, USF2, and alpha-Pal/Nrf-1 with the FMR1 promoter. Implications for Fragile X mental retardation syndrome. J. Biol. Chem. 276, 4357–4364 (2001).

35. Hauberg, M. E. et al. Common schizophrenia risk variants are enriched in open chromatin regions of human glutamatergic neurons. Nat Commun 11, 5581 (2020).

36. Yang, X. et al. Functional characterization of gene regulatory elements and neuropsychiatric disease-associated risk loci in iPSCs and iPSC-derived neurons. bioRxiv Preprint at 10.1101/2023.08.30.555359 (2023).

37. Kerimov, N. et al. eQTL Catalogue 2023: New datasets, X chromosome QTLs, and improved detection and visualisation of transcript-level QTLs. PLoS Genet 19, e1010932 (2023).

38. Doman, J. L., Sousa, A. A., Randolph, P. B., Chen, P. J. & Liu, D. R. Designing and executing prime editing experiments in mammalian cells. Nat. Protoc. 17, 2431–2468 (2022).

39. Turner, J. & Crossley, M. Cloning and characterization of mCtBP2, a co-repressor that associates with basic Krüppel-like factor and other mammalian transcriptional regulators. EMBO J. 17, 5129–5140 (1998).

40. Xiong, Y. et al. Differential coupling of KLF10 to Sin3-HDAC and PCAF regulates the inducibility of the FOXP3 gene. Am. J. Physiol. Regul. Integr. Comp. Physiol. 307, R608–20 (2014).

41. Li, S. et al. Microhomology-mediated end joining acts directly on replication forks to repair single-ended double-strand breaks. Mol. Cell 86, 1230–1246.e8 (2026).

42. Singh, T. et al. Rare loss-of-function variants in SETD1A are associated with schizophrenia and developmental disorders. Nat. Neurosci. 19, 571–577 (2016).

43. Singh, T. et al. Rare coding variants in ten genes confer substantial risk for schizophrenia. Nature 604, 509–516 (2022).

44. Higgs, M. R. et al. Histone methylation by SETD1A protects nascent DNA through the nucleosome chaperone activity of FANCD2. Mol. Cell 71, 25–41.e6 (2018).

45. Hoshii, T. et al. A non-catalytic function of SETD1A regulates cyclin K and the DNA damage response. Cell 172, 1007–1021.e17 (2018).

46. Hong, Y. et al. Impacts of different SETD1A mutations and genetic backgrounds on human induced pluripotent stem cell-derived hippocampal neurons. bioRxivorg Preprint at 10.64898/2026.10.07.756381 (2026).

47. Cheng, Y. et al. Sequencing-free whole-genome spatial transcriptomics at single-molecule resolution. Cell 189, 6208 (2026).

48. Bhaduri, A. et al. An atlas of cortical arealization identifies dynamic molecular signatures. Nature 598, 200–204 (2021).

49. Su, X. et al. Mutations of schizophrenia risk gene SETD1A dysregulate synaptic function in human neurons. Mol. Psychiatry 30, 5680–5693 (2025).

50. Song, X., Lu, J. & Zhu, P. Characterizing and mitigating cross-library PCR chimeras in Perturb-seq using Perturb-Audit. Blood Sci. 8, e00306 (2026).

51. Dixit, A. et al. Perturb-seq: Dissecting molecular circuits with scalable single-cell RNA profiling of pooled genetic screens. Cell 167, 1853–1866.e17 (2016).

52. Nam, A. S. et al. Single-cell multi-omics of human clonal hematopoiesis reveals that DNMT3A R882 mutations perturb early progenitor states through selective hypomethylation. Nat. Genet. 54, 1514–1526 (2022).

53. Chakravarti, D. & Mailander, P. C. Formation of template-switching artifacts by linear amplification. J. Biomol. Tech. 19, 184–188 (2008).

54. Sawada, T. et al. SETD1A regulates psychiatric gene networks involved in genomic stability and synaptic function in rare and sporadic schizophrenia. Nat. Commun. 17, 461 (2025).

55. Wang, C. et al. Scalable Production of iPSC-Derived Human Neurons to Identify Tau-Lowering Compounds by High-Content Screening. Stem Cell Reports 9, 1221–1233 (2017).

56. Consortium, Encode Project et al. Expanded encyclopaedias of DNA elements in the human and mouse genomes. Nature 583, 699–710 (2020).

57. Mölder, F. et al. Sustainable data analysis with Snakemake. F1000Res. 10, 33 (2021).

58. Köster, J. & Rahmann, S. Snakemake--a scalable bioinformatics workflow engine. Bioinformatics 28, 2520–2522 (2012).

59. Langmead, B. & Salzberg, S. L. Fast gapped-read alignment with Bowtie 2. Nat. Methods 9, 357–359 (2012).

60. Li, H. & Durbin, R. Fast and accurate short read alignment with Burrows-Wheeler transform. Bioinformatics 25, 1754–1760 (2009).

61. Li, H. et al. The Sequence Alignment/Map format and SAMtools. Bioinformatics 25, 2078–2079 (2009).

62. DePristo, M. A. et al. A framework for variation discovery and genotyping using next-generation DNA sequencing data. Nat. Genet. 43, 491–498 (2011).

63. Yu, G. et al. Prediction of efficiencies for diverse prime editing systems in multiple cell types. Cell 186, 2256–2272 e23 (2023).

64. Mathis, N. et al. Machine learning prediction of prime editing efficiency across diverse chromatin contexts. Nat. Biotechnol. 43, 712–719 (2025).

65. Petukhov, V. et al. Cell segmentation in imaging-based spatial transcriptomics. Nat. Biotechnol. 40, 345–354 (2022).

66. Jr, M. et al. Molecular, spatial, and functional single-cell profiling of the hypothalamic preoptic region. Yearb. Pediatr. Endocrinol. https://doi.org/10.1530/ey.16.1.11 (2019) doi:10.1530/ey.16.1.11.

67. Chen, K. H., Boettiger, A. N., Moffitt, J. R., Wang, S. & Zhuang, X. RNA imaging. Spatially resolved, highly multiplexed RNA profiling in single cells. Science 348, aaa6090 (2015).

68. Stuart, T. et al. Comprehensive integration of single-cell data. Cell 177, 1888–1902.e21 (2019).

69. Hao, Y. et al. Dictionary learning for integrative, multimodal and scalable single-cell analysis. Nat. Biotechnol. 42, 293–304 (2024).

70. Becht, E. et al. Dimensionality reduction for visualizing single-cell data using UMAP. Nat. Biotechnol. 37, 38–44 (2018).

71. Germain, P.-L., Lun, A., Garcia Meixide, C., Macnair, W. & Robinson, M. D. Doublet identification in single-cell sequencing data using scDblFinder. F1000Res. 10, 979 (2021).

72. Finak, G. et al. MAST: a flexible statistical framework for assessing transcriptional changes and characterizing heterogeneity in single-cell RNA sequencing data. Genome Biol. 16, 278 (2015).

73. Peidli, S. et al. scPerturb: harmonized single-cell perturbation data. Nat. Methods 21, 531–540 (2024).

74. Subramanian, A. et al. Gene set enrichment analysis: a knowledge-based approach for interpreting genome-wide expression profiles. Proc. Natl. Acad. Sci. U. S. A. 102, 15545–15550 (2005).

