## Extended Figures for "Genotype-resolved single-cell transcriptomics reveals context-dependent effects of genetic variants"

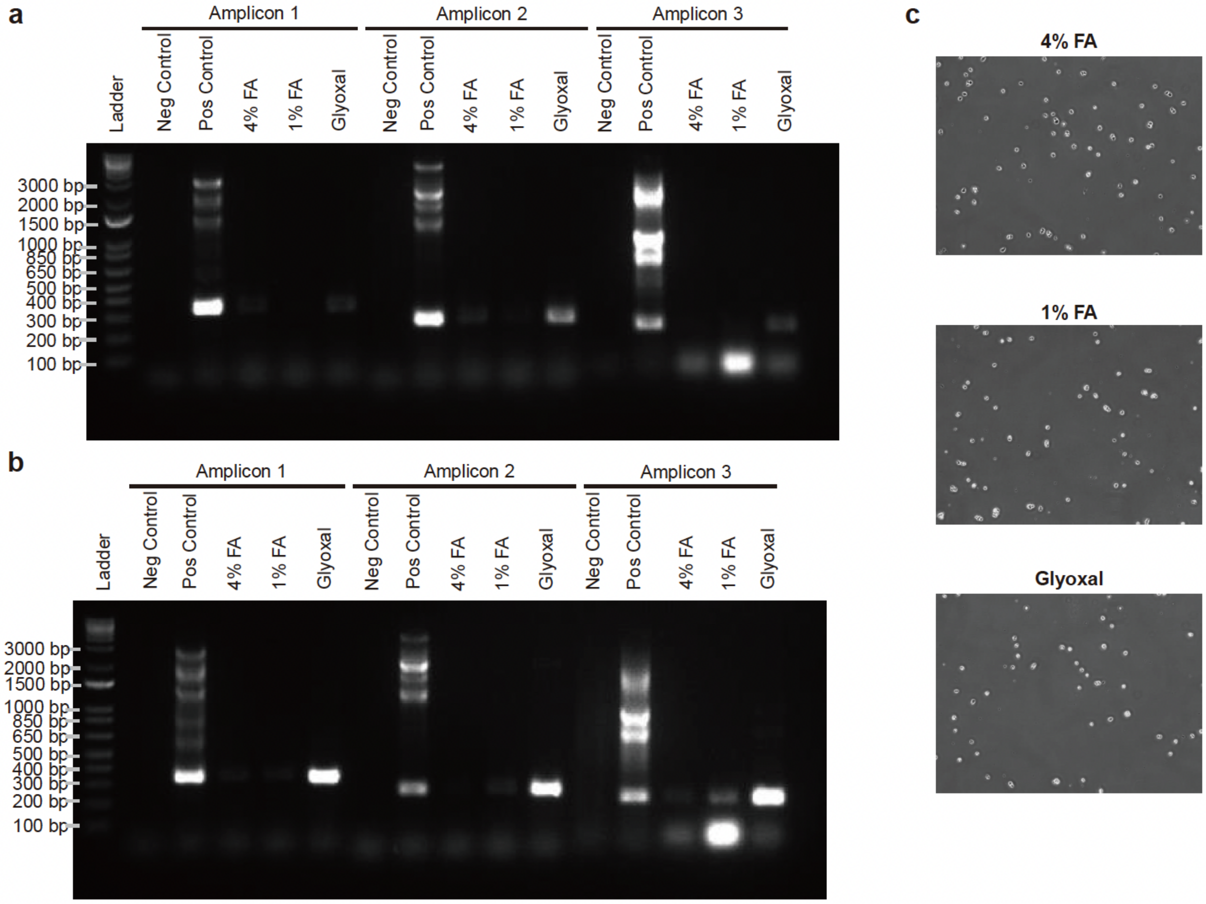


**Extended Data Figure 1. Evaluation of fixation conditions for genomic amplification and cell morphology. a,b,** Agarose gel electrophoresis of PCR products from three genomic loci in 293T (a) and WTC11 (b) cells following fixation with 4% formaldehyde (FA), 1% FA or glyoxal. Negative (Neg) and positive (Pos) controls used water and purified genomic DNA, respectively. DNA fragment sizes are indicated in base pairs (bp). **c,** Microscopy images of cells following fixation under the indicated conditions.

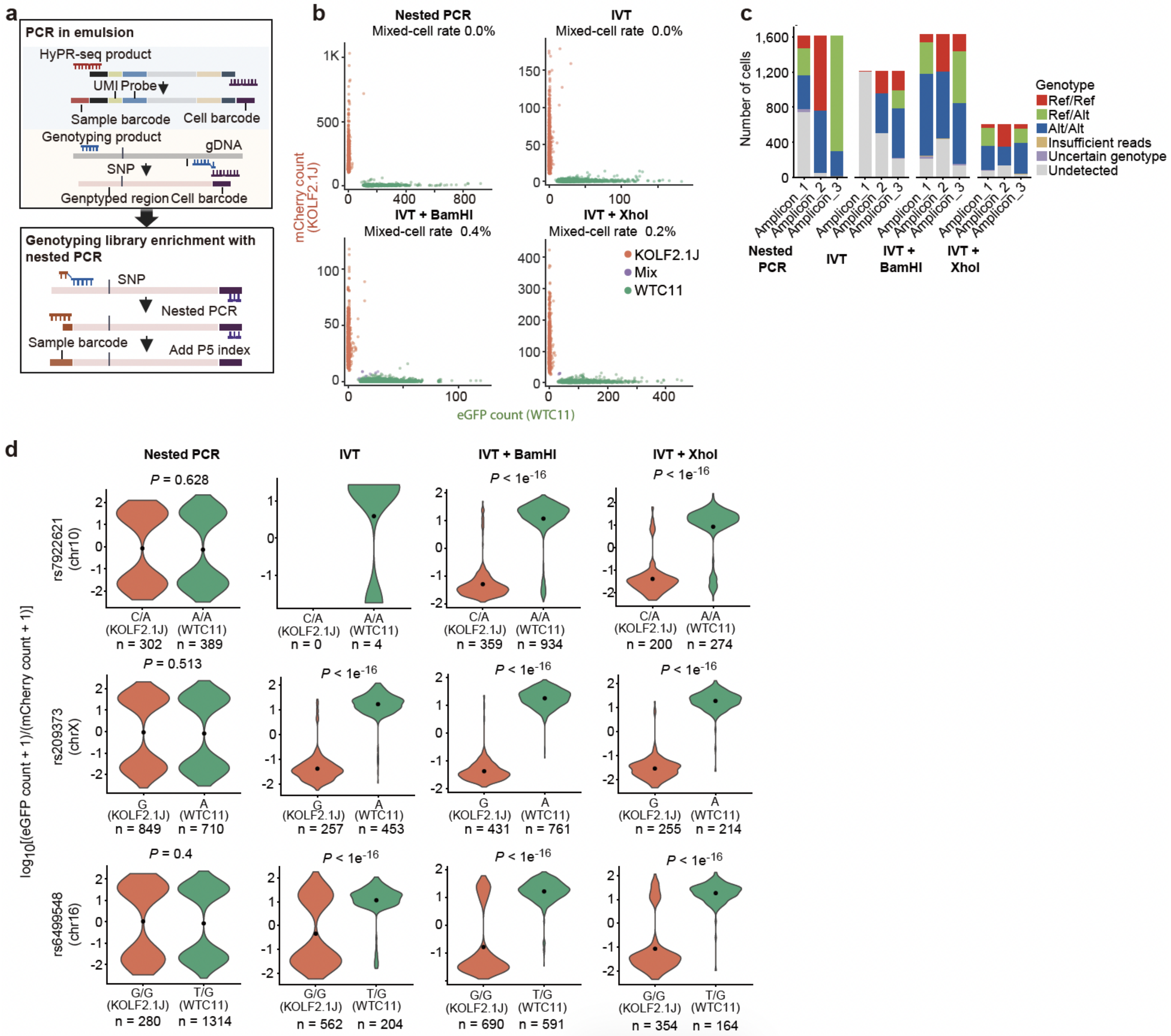


**Extended Data Figure 2. Optimization of genotyping library enrichment. a,** Schematic of the initial workflow combining HyPR-seq with genomic amplification during emulsion PCR, followed by nested PCR to enrich the genotyping library. UMI, unique molecular identifier. **b, e**GFP and mCherry transcript counts in individual cells processed using nested PCR, in vitro transcription (IVT), IVT with BamHI, or IVT with XhoI. Cells are colored by reporter-defined identity: KOLF2.1J (mCherry), WTC11 (eGFP), or mixed. The percentage of mixed barcodes is indicated for each condition. **c,** Numbers of cells assigned to each genotype or genotyping quality category at the three amplicons under the indicated conditions. **d,** Distributions of eGFP+ to mCherry+ ratio for cells assigned to the indicated genotypes under each enrichment condition. Columns correspond to rs7922621, rs209373 and rs6499548, respectively. Colors indicate the expected cell-line identity associated with each genotype. Cell numbers (n) are indicated. *P* values were calculated using a two-sided unpaired t-test.

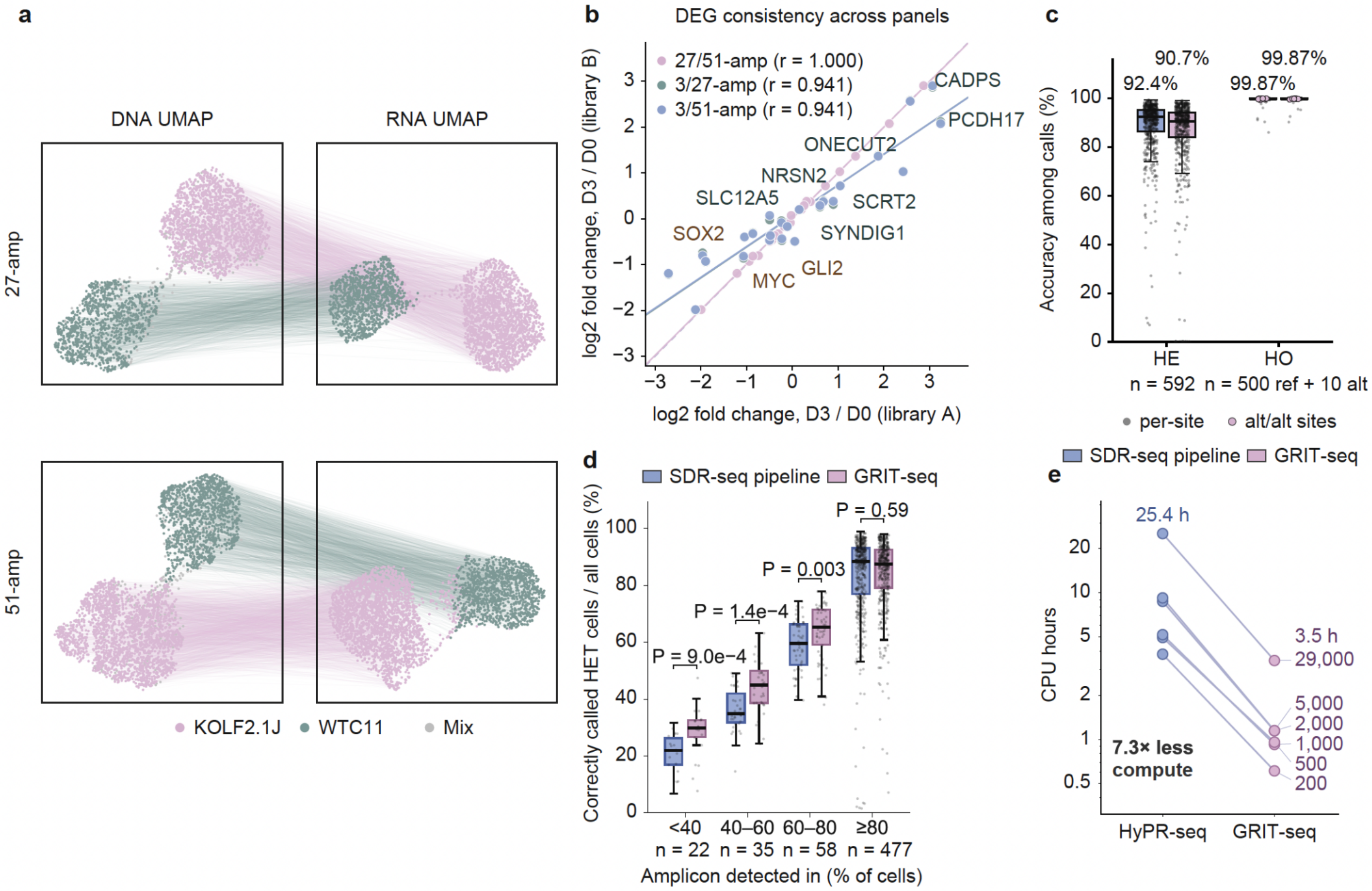



**Extended Data Figure 3. Cross-modal agreement and benchmarking of GRIT-seq pipeline. a,** DNA and RNA UMAPs for the 27- and 51-amplicon panels. Lines connect the same cell across modalities. Colours denote KOLF2.1J, WTC11 and mixed assignments. **b,** Day 3 WTC11 versus day 0 KOLF2.1J $\log_2$ fold changes for RNA targets across pairs of amplicon panels. Each point represents one target, and r denotes Pearson’s correlation coefficient. c, Genotyping accuracy among called genotypes at putative heterozygous (HE) and homozygous (HO) sites in published SDR-seq WTC11 datasets. HE sites were defined by pseudobulk variant allele frequencies (VAFs) of 0.35–0.65 (n = 592). HO sites included 500 homozygous reference sites (VAF < 0.05) selected by stratified sampling across the 120-, 240- and 480-amplicon panels and all 10 homozygous alternative sites (VAF > 0.95). Each dot represents an individual site. Grey dots represent individual sites, and outlined dots highlight homozygous alternate sites. **d,** Fraction of all evaluated cells called heterozygous at each heterozygous site, grouped by amplicon detection rate (n = 22, 35, 58 and 477 sites). *P* values are from Mann–Whitney U tests within each bin. **e,** Mean CPU hours across three runs for HyPR-seq and GRIT-seq expression quantification on subsets of 200–29,000 cells.

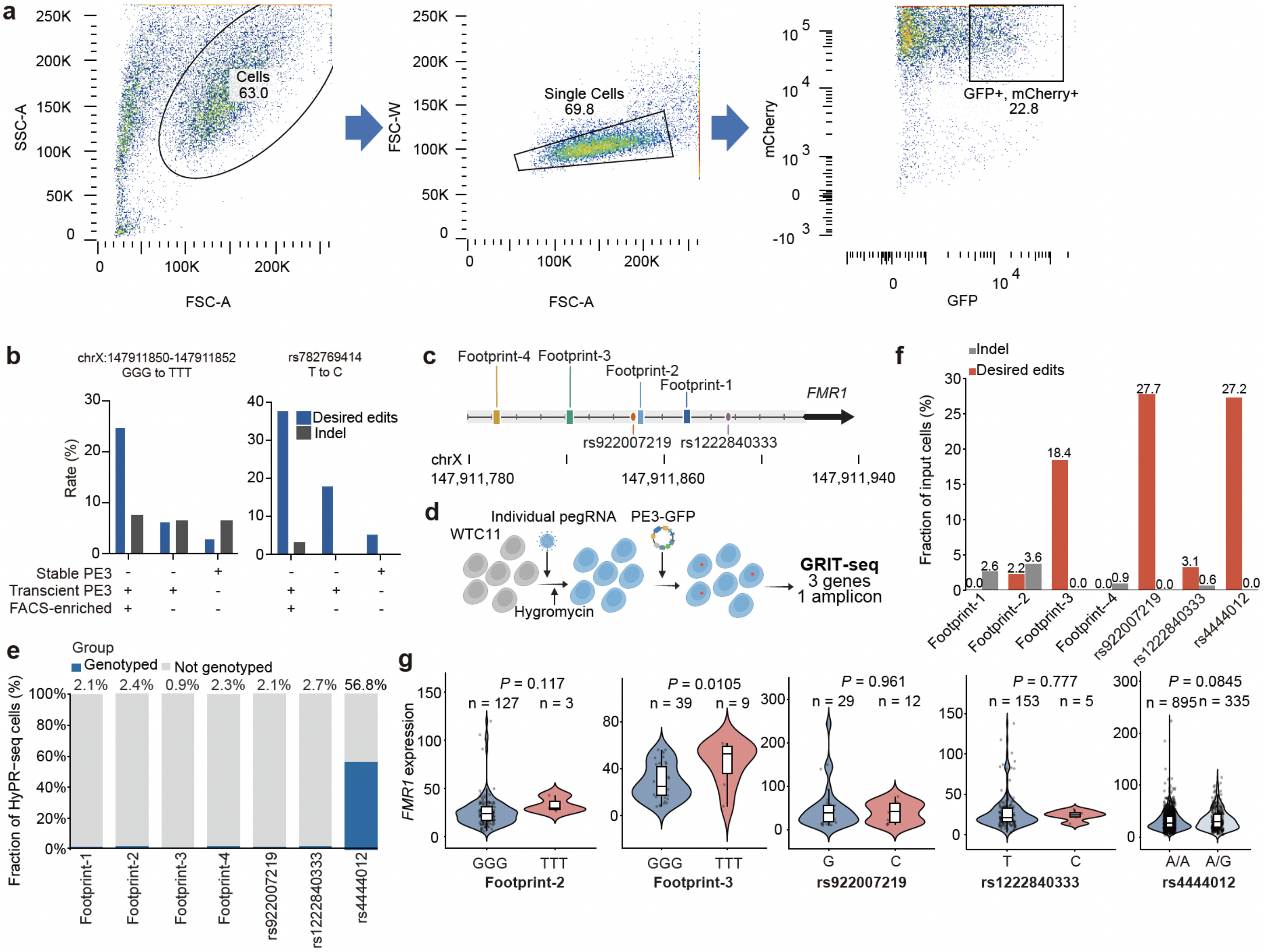


**Extended Data Figure 4. Targeted prime editing and single-cell profiling of regulatory sequences at the *FMR1* promoter.** **a,** Representative fluorescence-activated cell sorting (FACS) gating strategy for isolating $GFP^+mCherry^+$ single cells. **b,** Desired editing and indel frequencies at two target sites under the indicated stable or transient PE3 expression, with or without fluorescence-activated cell sorting (FACS) enrichment. **c,** Positions of four targeted footprints and two variants relative to *FMR1*. **d,** Experimental workflow for prime editing and GRIT-seq. **e,** Proportions of cells with and without genotype assignments for each prime editing. **f,** Desired editing and indel frequencies for each prime editing. **g,** *FMR1* expression in cells carrying unedited or edited sequences.

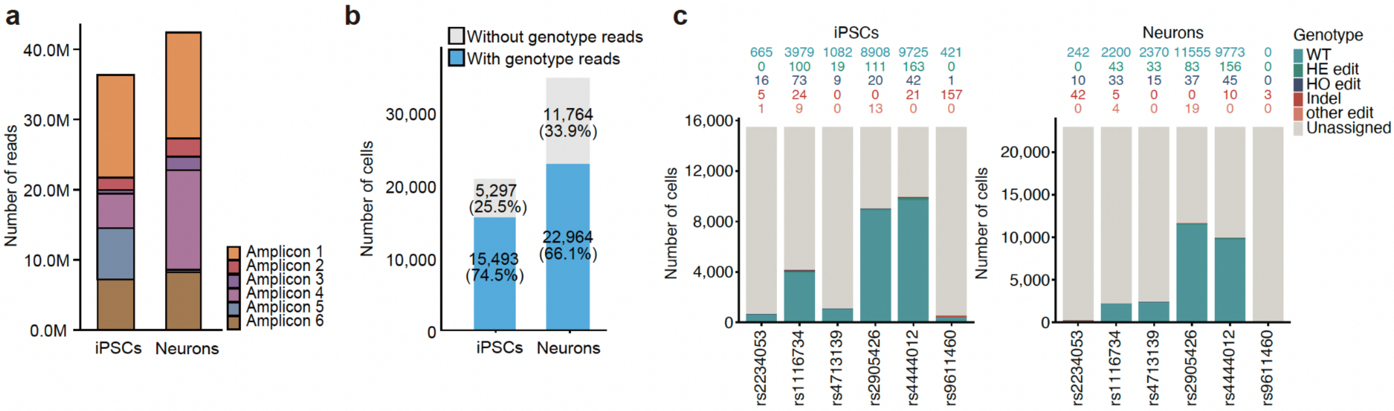


**Extended Data Figure 5. Genotyping coverage and editing outcomes in iPSCs and neurons. a,** Distribution of genotyping reads across six targeted amplicons in iPSCs and neurons. **b,** Numbers and percentages of expression-profiled cells with or without detected genotyping reads. **c,** Genotype classifications at each targeted SNP among cells with detected genotyping reads in b. Cells were classified as wild type (WT), heterozygous for the intended edit (HE edit), homozygous for the intended edit (HO edit), carrying an insertion or deletion (indel), carrying another edit, or having an unresolved genotype (Unassigned)**.** Colored numbers above each bar indicate cell counts for the corresponding categories, excluding unresolved genotypes.

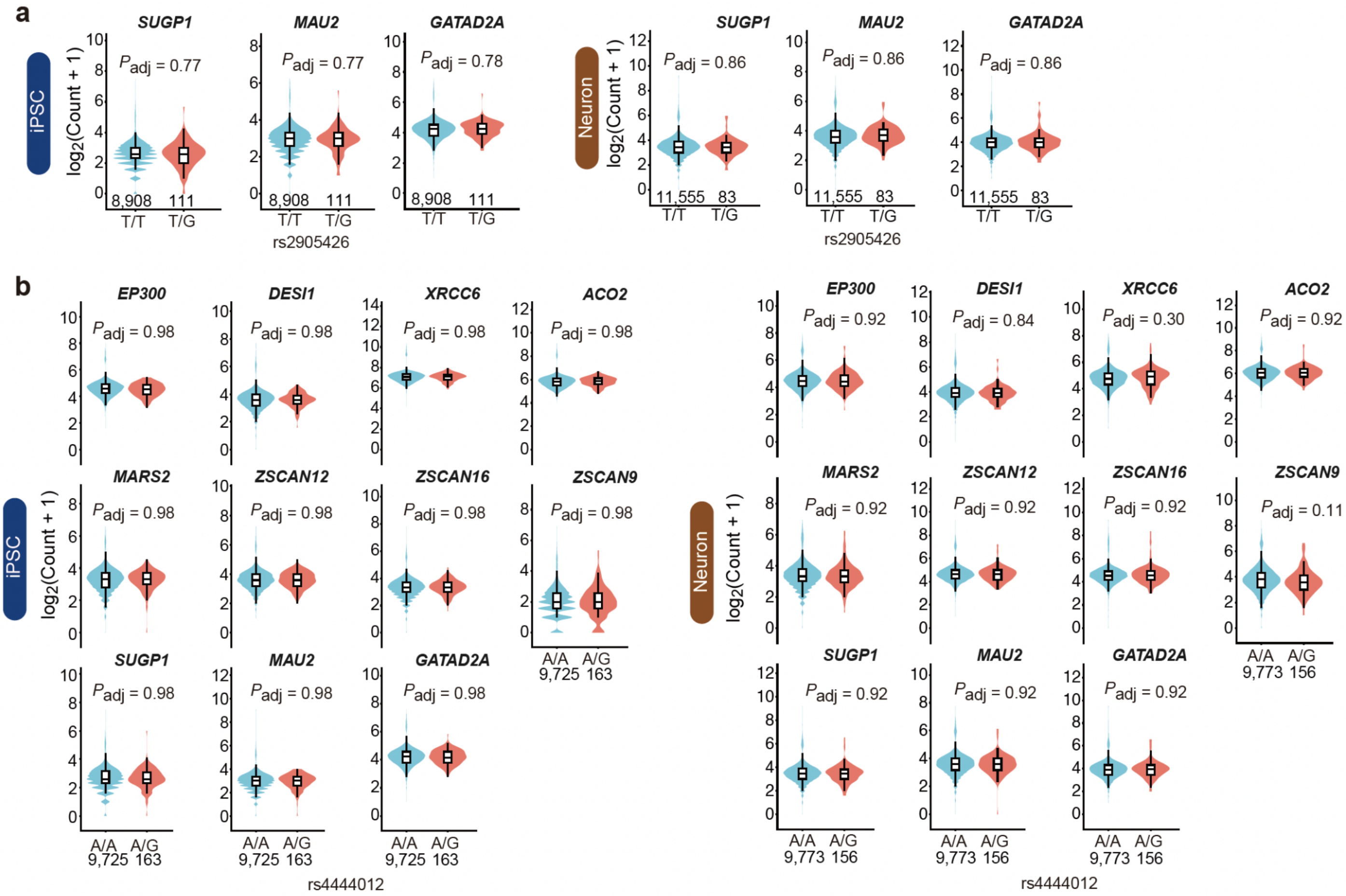


**Extended Data Figure 6. Expression analysis of SNPs with no detectable allelic effects. a,** Expression of the candidate target genes *SUGP1*, *MAU2* and *GATAD2A* in iPSCs and neurons carrying different genotypes at rs2905426. **b,** Expression of all target genes in iPSCs and neurons carrying different genotypes at control rs4444012. Expression is shown as $\log_2(\text{counts} + 1)$. Violin plots show expression distributions; box plots indicate medians (center lines), interquartile ranges (boxes) and the most extreme observations within 1.5× the interquartile range of the box limits (whiskers). Dashed lines, where shown, connect genotype medians. Numbers indicate cells per genotype. $P$ values were calculated using two-sided Wilcoxon rank-sum tests, with Benjamini–Hochberg correction across the tested genes separately for each SNP and cell stage.

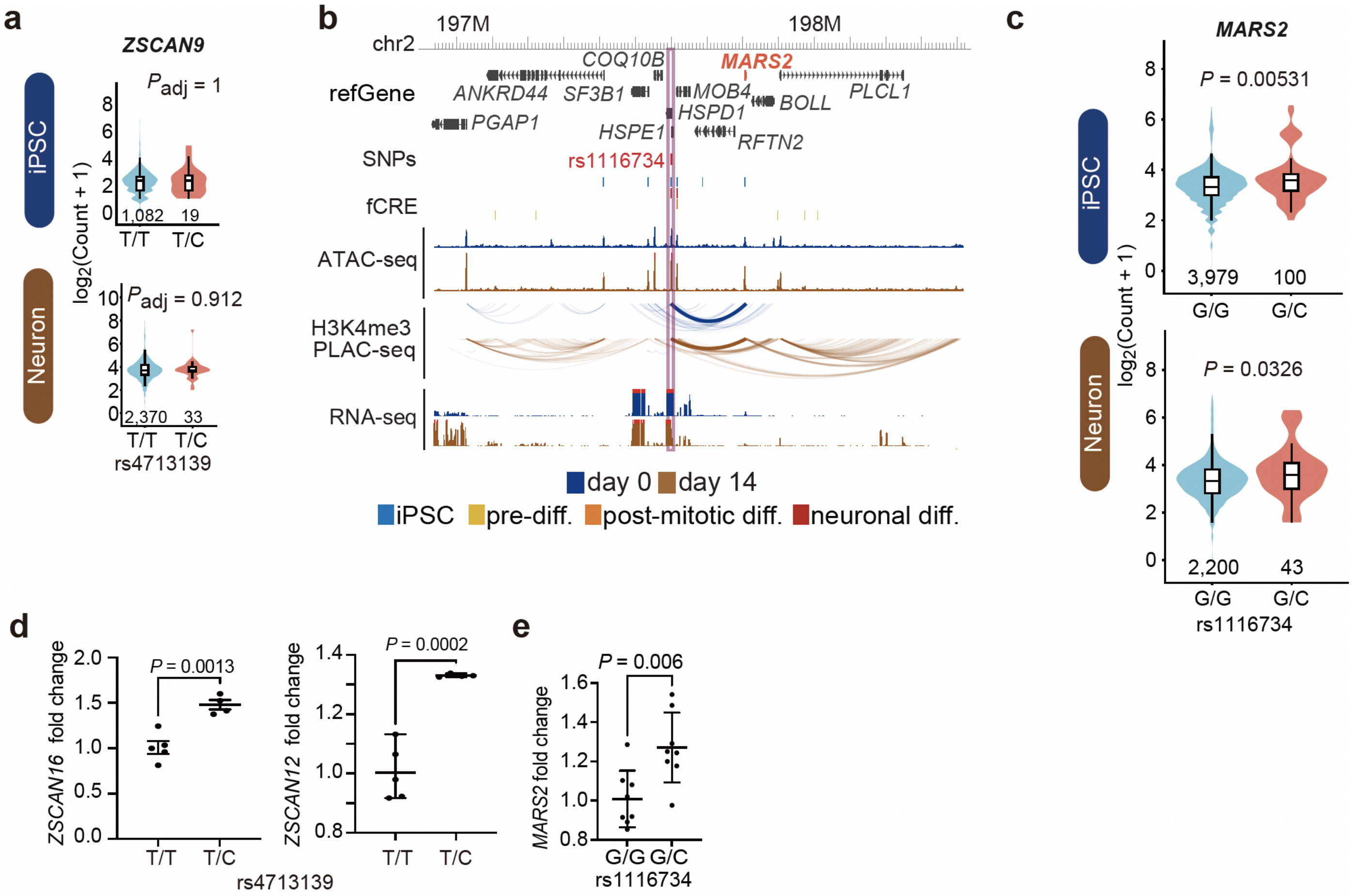


**Extended Data Figure 7. Expression effects and validation of functional non-coding variants. a,** *ZSCAN9* expression across rs4713139 genotypes in iPSCs and neurons. **b,** Genomic context of rs1116734, showing gene annotations, fCREs, ATAC-seq, H3K4me3 PLAC-seq and RNA-seq tracks. **c,** *MARS2* expression across rs1116734 genotypes. **d,** Clonal validation of *ZSCAN16* and *ZSCAN12* expression in unedited (T/T) and heterozygously edited (T/C) cells at rs4713139 (n = 5 and 4 clones, respectively)**. e,** Clonal validation of *MARS2* expression in unedited (G/G) and heterozygously edited (G/C) cells at rs1116734 (n = 8 clones per genotype). In a and c, violins show $\log_2(\text{count} + 1)$; boxes indicate medians and interquartile ranges, and whiskers extend to the most extreme values within 1.5 times the interquartile range. Numbers indicate cells. Genotype comparisons used two-sided Wilcoxon rank-sum tests (a and c). Benjamini–Hochberg correction was applied across selected target genes within each variant and cell stage. *P* values in d and e were calculated using a two-sided two-sample t-test. Summary bars in d and e indicate mean ± s.e.m..

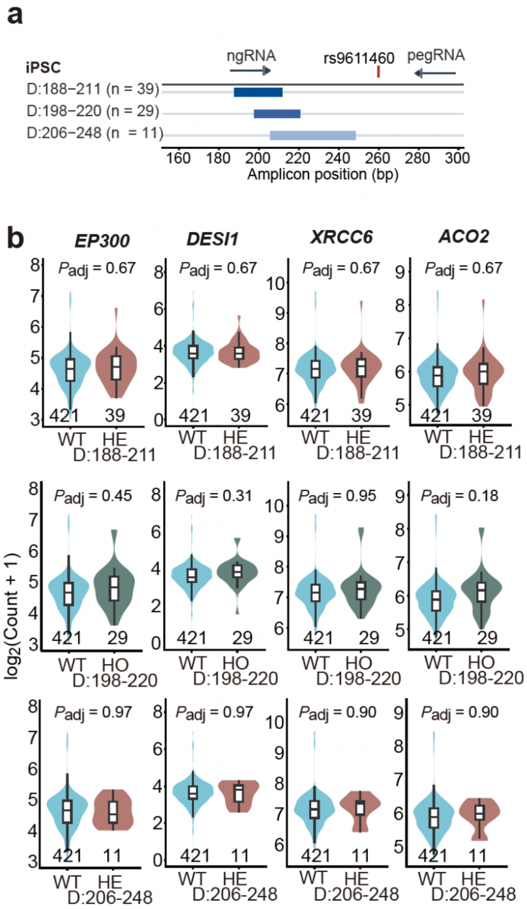


**Extended Data Figure 8. Expression analysis of indels generated during prime editing. a,** Positions of three recurrent deletions detected following prime editing of rs9611460 in iPSCs. Colored bars indicate deleted intervals, with coordinates relative to the amplicon. n indicates the number of cells carrying each indel. **b,** *EP300*, *DESI1*, *XRCC6* and *ACO2* expression in WT iPSCs and cells carrying heterozygous or homozygous (HO) deletions. Expression is displayed as $\log_2$(count + 1). Violins show expression distributions; boxes indicate medians and interquartile ranges, and whiskers extend to the most extreme values within 1.5 times the interquartile range. Numbers indicate cells per group. *P* values were calculated using two-sided Wilcoxon rank-sum tests and adjusted using the Benjamini–Hochberg method.

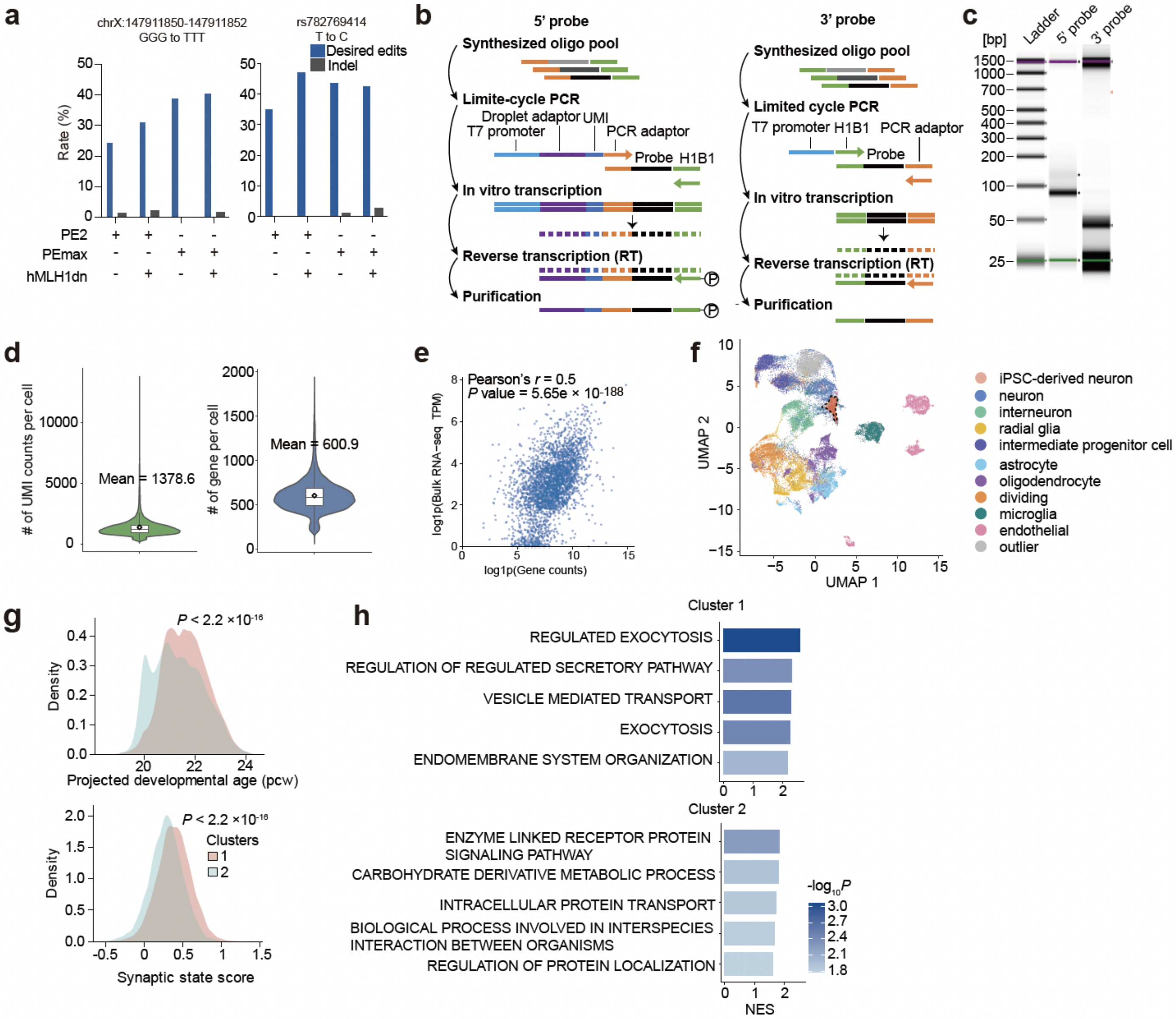


**Extended Data Figure 9. Optimization of GRIT-seq and transcriptional profiling of human iPSC-derived excitatory neurons.** **a,** Prime-editing efficiencies at three test loci for nCas9/RT and PEmax, each with or without dominant-negative human MLH1 (hMLH1dn). **b,** Workflow for generating pooled 5′ and 3′ gene expression probes. Synthesized oligonucleotide pools were amplified by limited-cycle PCR, transcribed in vitro, reverse-transcribed and purified. **c,** Size profiles with Tapestation of the purified 5′ and 3′ probe pools alongside an electronic molecular size ladder. **d,** Distributions of unique molecular identifier (UMI) counts and detected genes per cell. **e,** Gene-level correlation between gene counts and bulk RNA-seq expression in iPSC-derived neurons. Each point represents one gene. Both measures were log1p-transformed. **f,** UMAP projection of iPSC-derived neurons (salmon) onto a human brain single-cell reference atlas, coloured by annotated cell type. **g,** Density distributions of projected developmental age (top, post-conception weeks) and synaptic state scores (bottom) for neuronal clusters 1 and 2. **h,** Top Gene Ontology biological processes enriched in each neuronal cluster.

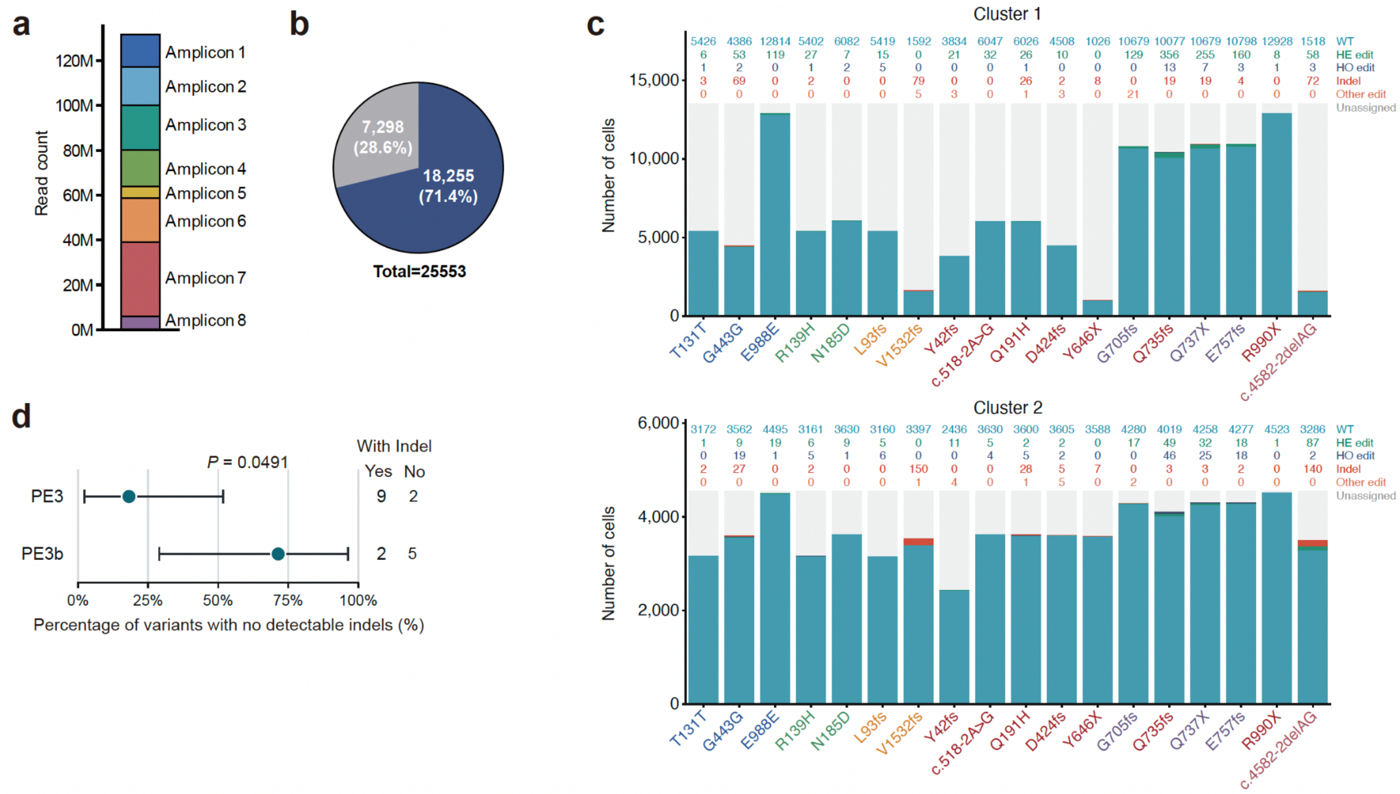


**Extended Data Figure 10. Single-cell genotyping of *SETD1A* variants in human iPSC-derived excitatory neurons.** **a,** Distribution of genotyping sequencing reads across the eight *SETD1A* amplicons. **b**, Pie chart showing the proportion of transcriptomically profiled cells with and without genotype calls. **c,** Genotype calls for 18 *SETD1A* variants in neuronal clusters 1 (top) and 2 (bottom). **d,** Percentage of *SETD1A* variants with no detectable indels for PE3 and PE3b designs. Points indicate observed proportions and horizontal bars represent exact 95% binomial confidence intervals. Numbers on the right indicate the number of variants with and without detectable indels. Two-sided Fisher’s exact test.

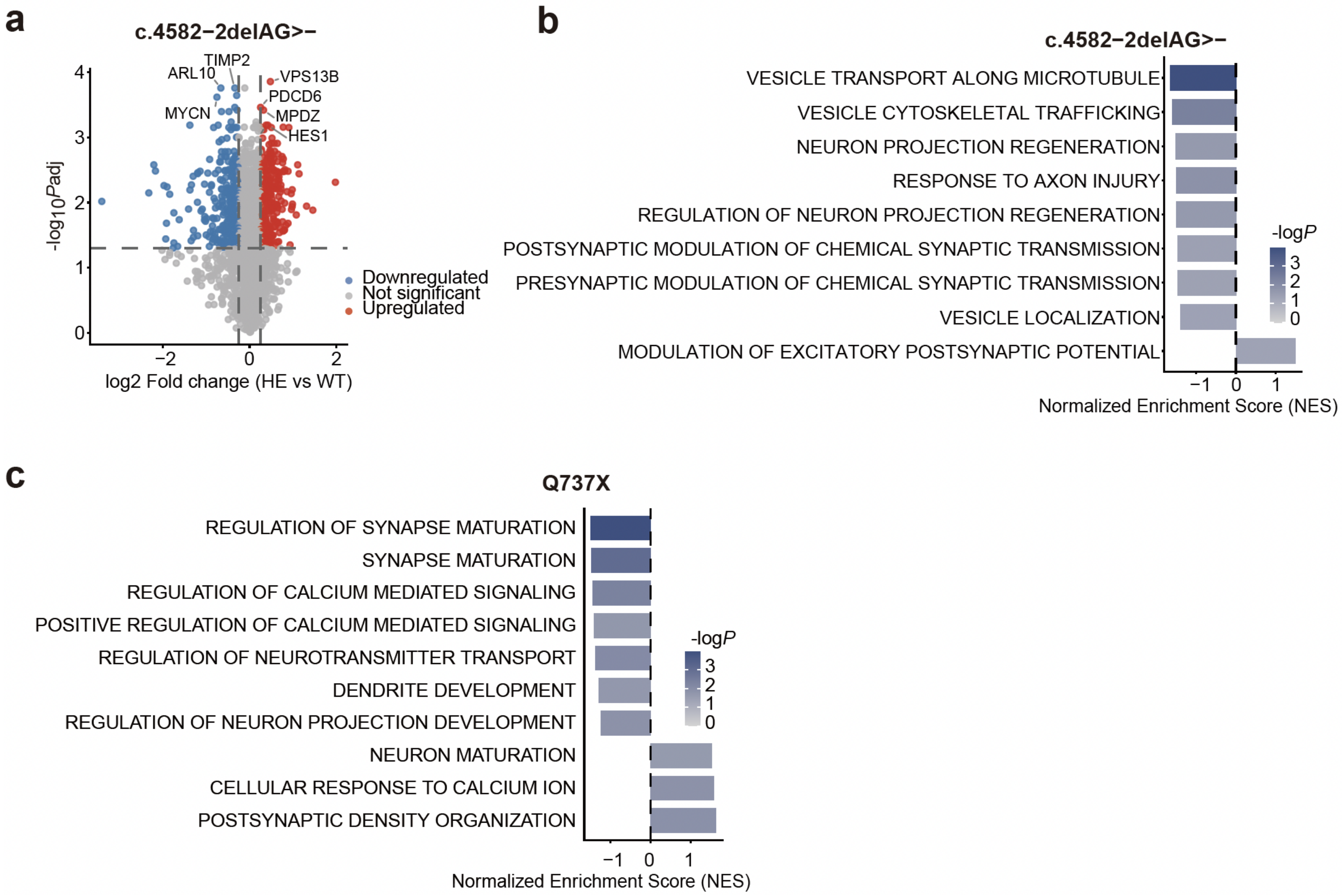


**Extended Data Figure 11. Transcriptional effects of two *SETD1A* variants in human iPSC-derived excitatory neurons. a,** Volcano plots of differential gene expression in heterozygously edited (HE) versus wild-type (WT) neurons within cluster 2 for c.4582−2delAG>-. Red and blue indicate significantly upregulated and downregulated genes, respectively, and grey indicates genes that did not meet both thresholds. Dashed lines mark an adjusted P value of 0.05 and $\log_2$ fold changes of ±0.25. **b,c,** Gene set enrichment analysis of selected Gene Ontology biological processes for c.4582−2delAG>- (b) and Q737X (c). Positive and negative normalized enrichment scores (NES) indicate enrichment among genes upregulated and downregulated in HE neurons relative to WT neurons, respectively. Bar colour indicates $-\log_{10}(P)$.

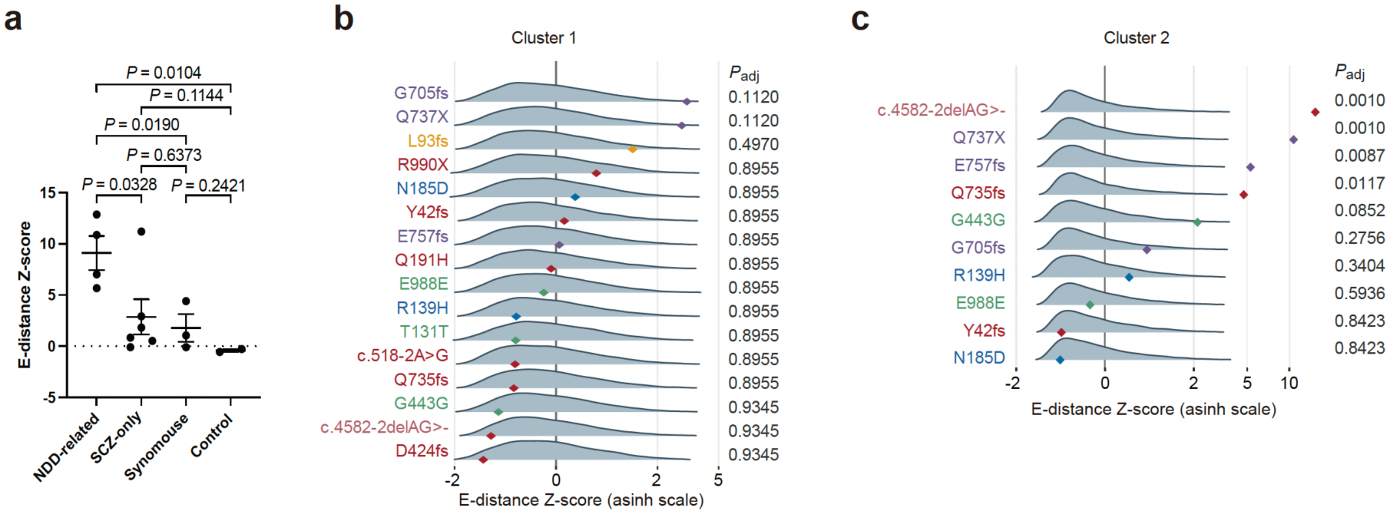


**Extended Data Figure 12. Cluster-specific transcriptomic effects of *SETD1A* variants. a,** Comparison of E-distance Z-scores between *SETD1A* variant groups**.** Horizontal bars indicate means, and error bars indicate s.e.m.. Two-sided pairwise Welch’s t-tests were used for comparisons. **b-c,** E-distance between heterozygously edited and wild-type neurons in cluster 1 (b) and cluster 2 (c). Diamonds indicate observed Z-scores relative to null distributions generated from 10,000 permutations (shaded curves). Z-scores are displayed on an inverse hyperbolic sine (asinh) scale. Benjamini–Hochberg-adjusted P values are shown on the right, with correction applied separately within each cluster.
